# Selective modulation of G protein coupled receptor signaling through the third intracellular loop

**DOI:** 10.64898/2026.12.28.776507

**Authors:** Fredrik Sadler, Mohammadamin Safdari, Morrhyssey A. Benz, Grady Kestler, Ning Ma, Andrei S. Rodin, Sergio Branciamore, Nagarajan Vaidehi, Sivaraj Sivaramakrishnan

## Abstract

Despite the structure-to-function relationship of the core GPCR fold being well understood, the disordered termini and loop regions that span the seven alpha helices of the GPCR fold are broadly uncharacterized. One such disordered region is the third intracellular loop (ICL3) that allosterically regulates both the strength and specificity of the receptor signaling response. The unique sequence composition of ICL3 differentiates individual receptor subtypes, making it an attractive feature to consider for drug discovery. However, the lack of protein structure in ICL3 makes this premise challenging. We devise a strategy to stabilize the ICL3 in isolation, while retaining its native structural topology and conformational ensemble. We use this strategy to discover single domain antibodies (Vhh) that bind ICL3s of the beta-adrenergic receptor (β-AR) subfamily of GPCRs and act as positive allosteric modulators (PAMs). Two PAM-Vhh, one a specific modulator of β2AR and the other a specific modulator of β3AR, act through similar mechanisms of action, mediated by proximity of the Vhh binding site to the cytoplasmic exposed ends of the transmembrane helices neighboring the ICL3 region. We find that β-AR Vhh differentially modulate signaling downstream of their target receptors, with the β3AR targeted Vhh enhancing signaling through multiple pathways that, in turn, can promote metabolic activation of human adipocytes. We illustrate the general utility of this approach by discovering selective PAM and negative allosteric modulator (NAM) Vhh for GPCRs with disparate signaling properties. Our results demonstrate that ICL3 is a highly specific site for GPCR allosteric modulation, with the potential to be transformative for use cases that demand a low side effect burden.

## Introduction

Intrinsically disordered protein regions (IDRs) are established as regulators of diverse cellular signaling processes^1^. Combinatorial binding motifs and post translational modification sites are often contained within IDRs, enabling differential signaling outcomes based on cellular context. Furthermore, the conformational ensemble of an IDR can be allosterically coupled to the structural ensemble of the protein containing it, thereby providing a means of “tuning” protein function. This property has been demonstrated in G protein coupled receptors (GPCR), whereby cytosolically exposed disordered loop and terminal regions control access to the receptor by downstream signaling effectors through the conformational ensemble that they occupy^2–4^. Through these functional properties, IDRs have the potential for guiding the type(s) of intracellular signals and their strengths downstream of a GPCR target.

Drug discovery approaches against GPCRs are often rooted in structural insights, whereby receptor ligands are designed and optimized through an atomic understanding of its interaction with and structural effects on the receptor^5^. However, the lack of structurally defined binding sites within IDRs impedes these drug discovery approaches against them^6^. Nonetheless, lipopeptide modulators derived from the intracellular domains of GPCRs, termed pepducins^7^, induce signaling outcomes that are distinct from small-molecule orthosteric and allosteric ligands, leading to equivalently unique physiological responses^8,9^. Pepducins provide precedence for leveraging IDRs for GPCR drug discovery. Approaches that provide a mechanistic basis for such utilization of IDR function would therefore be foundational for therapeutic applications.

Breakthroughs in protein design enable conformational trapping of disordered proteins^10^, and demonstrate the utility of conformational trapping of disordered proteins in modulating cellular signaling processes^11^. Our group previously described how signaling outcomes downstream of the beta 2 adrenergic receptor (β2AR), a prototypical GPCR, are manipulated through the conformation of its disordered third intracellular loop (ICL3)^12^. In this study, we sought to understand how ICL3 and its conformational properties can be exploited to modulate receptor signaling processes. To do so, we describe a method to characterize and discover single domain antibodies (Vhh), useful tools for protein conformational selection^13,14^, that target the ICL3 region. Using these Vhh, we detail a mechanism for selective modulation of GPCR signaling for receptors with distinct ICL3 sequence compositions. Based on this proposed mechanism, we discover modulatory Vhh that target the ICL3s of receptors where subtype selectivity is a challenge: β3AR, the cholecystokinin 1 receptor (CCK1R), and the dopamine 3 receptor (D3R).

## Results

### HEPN captures ICL3 conformational dynamics from its native receptor context

Methodological approaches have been developed to resolve conformational sub-states of disordered regions of GPCRs, as well as conversions between these conformational states^2–4^. These methods integrate spectroscopic techniques with other functional assays and computational approaches to gain insight into the disordered region conformation-to-function relationship. As an alternative, we sought a simplified approach to detect modulation of disordered region conformation, with the goal of using this approach to discover disordered region modulators. To do so, we developed a method to display ICL3 in its native orientation in an orthogonal scaffold (Figure 1a), inspired by approaches to display peptides as loops within a stable globular fold^15^. This method, termed HEPN ICL3, fuses the loop, as well as cytosol-exposed ends of transmembrane helices 5 (TM5) and TM6 (β2AR residues 217-275, GPCR residues 5.56-6.37), within an anti-parallel coiled coil containing higher eukaryotes and prokaryotes nucleotide binding (HEPN) domain (Supporting Figure 1a). HEPN ICL3 can be purified to homogeneity and is monodisperse by size-exclusion chromatography (Supporting Figure 1b-c).

**Figure 1.**
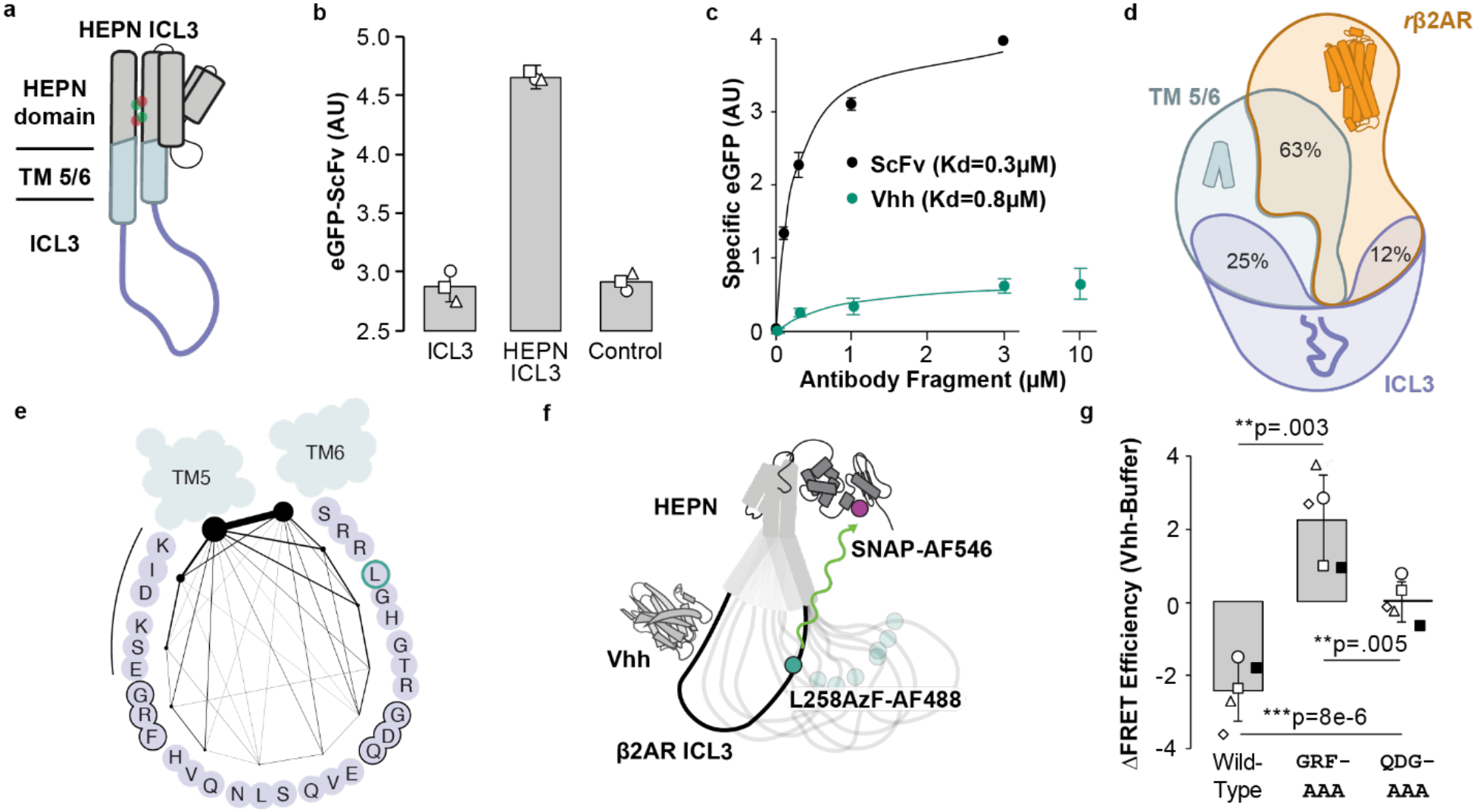
HEPN ICL3, a method to characterize conformational dynamics of an intrinsically disordered loop region. **a**. Schematic of HEPN ICL3 construct. Residues of the GPCR ICL3 and adjoining TM 5/6 are fused into an antiparallel coiled coil domain in an archaeal HEPN homolog (pdb id: 1wol). Shading in HEPN domain indicates coiled-coil residue pairing. **b.** Immunoabsorbent binding assay of eGFP-tagged ScFv5 (ScFv), derived from the β2AR antibody Mab5, to surface immobilized peptide composed of the β2AR ICL3 sequence (ICL3), surface immobilized HEPN β2AR ICL3, or a control well with no antigen immobilized. Bars represent mean ± standard deviation from N=3 independent experiments. **c.** Immunoabsorbent HEPN β2AR ICL3 binding assay of eGFP-tagged antibody fragments derived from the β2AR antibody Mab5. Fragments shown are ScFv5 (ScFv), and VhhL5v4A (Vhh). Points indicate the mean ± standard error of mean for 3 independent experiments, and line indicates the fit of mean values. **d.** Inter-region dependencies derived from the Bayesian network model generated from the MD simulation trajectories. Regions of the receptor: TM5/6 of the HEPN construct (residues 217-231 on TM5 and residues 262-275 on TM6), ICL3 (residues 232-261), and *r*β2AR (remaining residues in β2AR). Overlaps are the relative aggregated dependency strength between any two regions. **e.** The Bayesian subnetwork for the residues in TM5, ICL3, and TM6 regions (Figure 1d). Nodes representing TM5 and TM6 residues are aggregated, and nodes representing ICL3 residues are grouped into sets of 3 residues. Node size indicates the weighted degree of each grouping. Edge thickness indicates total edge weight between groupings. Binding site of VhhL5v4A underlined (Supporting Figure 1f-g), mutagenized sets of residues (“GRF”, “QDG”) and labeling site of FRET sensor (Figure 1f) outlined. **f.** FRET-based HEPN ICL3 conformational sensor. Position 258 (L258) is mutated to Azido-phenylalanine (AzF) and labeled with Dibenzylcyclooctyne (DBCO)-AzDye 488 (AF488). A SNAP tag fused to the N-terminus of ICL3 is labeled with Benzylguanine (BG)-Alexa Fluor 546 (AF546). **g.** Change in FRET efficiency upon treatment of 1.5 µM VhhL5v4A for wild-type, GRF-AAA mutant, and QDG-AAA mutant (N=4 independent experiments). Statistical comparisons shown are from one-way ANOVA followed by Tukey’s post-hoc significance test, where ** indicates p<0.01 and*** indicates p<0.001 (F=34.3, p=6e-5, 9 degrees of freedom).

**Supporting Figure 1.**
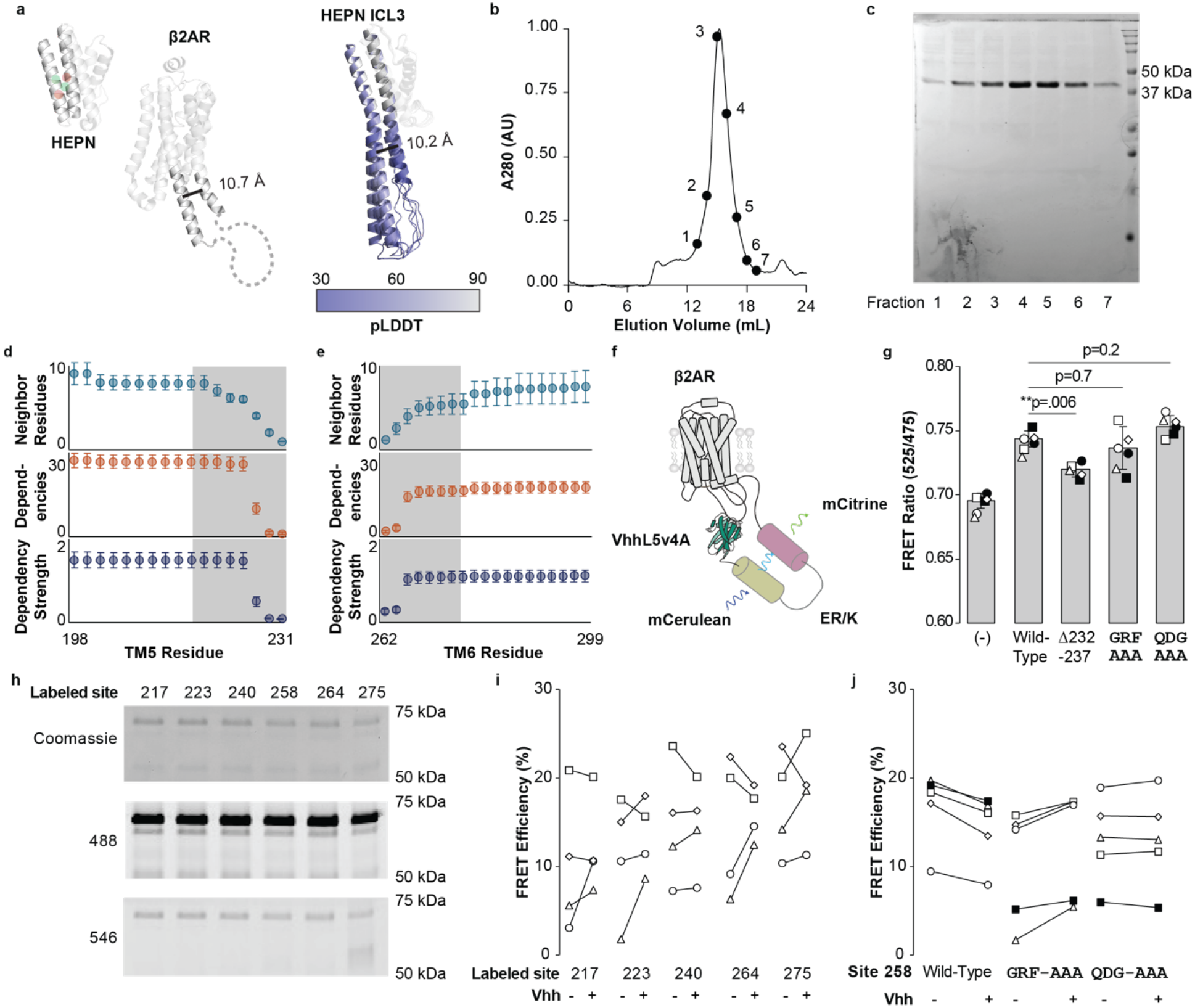
Supporting data for Figure 1. **a.** Protein structures of HEPN (pdb id: 1wol), β2AR (pdb id: 3sn6)^21^, and top 5 Colabfold predicted structures^22–26^ of HEPN ICL3 chimeric construct. Distances shown are between the ca atoms of residues 5.59 and 6.34 in β2AR, and the average distance between these two residues in models. Shading of models indicates model confidence score (pLDDT). **b.** Representative size-exclusion chromatogram of HEPN β2AR ICL3. Collected fractions are indicated and numbered. **c.** SDS-PAGE gel of HEPN β2AR ICL3 size exclusion fractions from (**b**). 1% of each fraction is loaded (10 µL of 1 mL fraction). Expected molecular weight is 41.4 kDa. (**d**-**e**). Rationalization of the HEPN model system from Bayesian network modeling of in silico cleaving to identify the minimal independent unit of HEPN system. We compute three graph-based features: (top) Neighbor Residues - the number of nodes, (middle) Dependencies - the number of edges, and (bottom) Dependency Strength - the total edge weight. The shaded gray areas defined as TM5 and TM6 residues. **f.** Schematic of FRET sensor used to measure β2AR-VhhL5v4A interaction **g.** Live cell basal FRET ratio of β2AR-VhhL5v4A constructs. (-) indicates no Vhh control. Bars indicate mean ± standard deviation from N=6 independent experiments. Statistical comparisons shown from one-way ANOVA followed by Tukey’s post-hoc significance test, where ** indicates p<0.01 (F=34.3, p=8e-20, 25 degrees of freedom). **h.** SDS-PAGE gel of β2AR HEPN ICL3 mutants labeled with DBCO-AF488 and BG-AF546. Position indicates residue number in the parent β2AR sequence that is mutated to an amber stop codon to facilitate AzF incorporation. ∼6 pmol labeled protein loaded in each well. Gel is analyzed three ways: top, image of Coomassie stained gel; middle, unstained gel scanned on a fluorescence gel imager (excitation 473nm, long pass emission 510-); bottom, unstained gel scanned on fluorescence gel imager (excitation 532nm, long pass emission 570-). The expected molecular weight of each protein is 43.4 kDa. Uncropped image shown in Supplementary Figure 1. **i.** FRET efficiency of HEPN β2AR ICL3 FRET sensors, where different positions indicated in (**h**) are labeled with DBCO-AF488. **j.** FRET efficiency data from Figure 1g. For (i-j), points indicate biological replicates, connecting buffer-only to 1.5 µM VhhL5v4A treatment.

We assessed whether isolation of the ICL3 in this format retains properties of the loop by measuring binding of antibody fragments to HEPN ICL3. These antibody fragments were derived from Mab5, an antibody that bind the full length, folded β2AR^16,17^. We find that a single chain variable fragment (ScFv) derived from the heavy and light chains of Mab5 binds HEPN ICL3, whereas the ScFv is unable to bind a free peptide composed of the ICL3 sequence (Figure 1b). Furthermore, VhhL5v4A, a Vhh derived from the light chain of Mab5^12^, is also able to bind HEPN ICL3, albeit with lower affinity and with lower specific binding signal than the ScFv (Figure 1c).

Based on HEPN ICL3 capturing these binding interactions, we examined whether the HEPN ICL3 emulates native conformational dynamics of the receptor. To analyze the conformational dynamics captured in the TM5-ICL3-TM6 region included in HEPN ICL3, we derived a Bayesian network^18,19^ using previously developed software^18^ from a 22 µs all atom molecular dynamics (MD) simulation dataset of β2AR with its ICL3 included^4^. This simulation dataset captured a broad conformational ensemble of ICL3, ranging from “closed” states that block the G protein binding site to “open” states that allow for G protein binding site. We grouped individual nodes (protein residues) in the Bayesian network into three disjoint regions of the receptor: the ICL3 region, the intracellular TM5 and TM6 regions, and the remaining residues in the receptor (*r*β2AR) (Figure 1d). In a Bayesian network, the immediate informational neighborhood (See Methods for details) of any target region is the minimal set of residues from the remaining two regions that makes the target region conditionally independent from the rest of the protein. We used this to corroborate the inclusion of TM5 and TM6 residues in HEPN ICL3. *In silico*, we varied the composition of the set of TM5/6 residues by incrementally adding one residue at a time up the TM5 and TM6 helices from the intra- to extra-cellular domain (Supporting Figure 1d-e). We counted the number of TM5/6 residues that lie in the immediate informational neighborhood of the ICL3 region and observe diminishing returns when including the TM5 and TM6 residues farther towards the extracellular domain. Similar results are observed when we count the number of edges and total edge weight between ICL3 and TM5/TM6. This supports the choice of residues 217-275 in HEPN ICL3 because this residue set contains most of the TM5/6 residues in the immediate informational neighborhood of ICL3.

Additionally, we computed the total strength of dependency between each pair of regions by summing the Bayesian network-derived edge strengths of the edges directly connecting the two regions. These values provide a measure of total dependency between the regions at 25% (ICL3-TM5/6), 12% (ICL3-*r*β2AR), 63% (TM5/6-*r*β2AR) (Figure 1d). The inter-region dependency structure lends further support to the notion that allosteric communication between ICL3 and the receptor is relayed through the cytoplasmic ends of TM5 and TM6 that are included in HEPN ICL3. Analysis of the TM5/6-ICL3 subnetwork (Figure 1e) extracted from the Bayesian network model of the whole receptor shows that the strongest correlated behavior occurs through residues in the N- and C-terminal ends of ICL3. The hub at the C-terminal end of ICL3 contains a previously characterized autoregulatory region that folds over the cytoplasmic cavity of the receptor to block G protein binding^4,20^. Therefore, we infer that the communication with TM5 and TM6 captures a compaction of the disordered region that reflects “closed” states of ICL3. On the other hand, the hub at the N-terminal end surfaced by the Bayesian network reflects uncharacterized dynamics of the ICL3 region.

The hub at the N-terminal end of ICL3 overlaps with the binding site of β2AR antibody fragments (Supporting Figure 1f-g)^12,17^. Given that β2AR Vhh can modulate receptor activity, presumably through conformational effects on ICL3^12^, we hypothesized that the N-terminal region is likely important for controlling ICL3 conformation. To test this hypothesis, we measured VhhL5v4A-induced changes in the conformation of HEPN ICL3 using a FRET sensor, mediated by a donor fluorophore inserted into the ICL3 sequence and an acceptor fluorophore at the N-terminus of HEPN ICL3 (Figure 1f). We screened positions throughout the HEPN ICL3 for fluorophore insertion, finding that the FRET sensors are expressed, purified, and labeled with similar efficiencies (Supporting Figure 1h). Of the sites scanned, position 258 decreases in FRET efficiency upon treatment with 1.5 µM VhhL5v4A (Figure 1g, Supporting Figure 1i-j), indicative of a conformational change in HEPN ICL3 induced by the Vhh. The conformational sensitivity of position 258 is consistent with our previously reported β2AR FRET sensor, wherein agonist and signaling effector binding induce “open” conformations of ICL3 that extend out from the G protein binding cavity^4^.

To gain further insight into the Vhh-induced conformational change detected by the HEPN ICL3 FRET sensor, we mutagenized N- and C-terminal positions in the ICL3 region. VhhL5v4A is unable to modulate the FRET efficiency of the C-terminal mutant FRET sensor (QDG-AAA), suggesting that the decrease in FRET observed in the wild-type sensor represents a transition to “open” states of ICL3 (Figure 1g, Supporting Figure 1j). In contrast, VhhL5v4A induces an increase in FRET Efficiency in the N-terminal mutant (GRF-AAA), the opposite effect of the wild-type FRET sensor.

VhhL5v4A retains binding to both the QDG-AAA and the GRF-AAA mutant receptor (Supporting Figure 1g), suggesting that the deviations in VhhL5v4A-induced FRET efficiency changes from the respective mutations stem from changes in ICL3 conformational properties.

### N- and C-terminal regions differentially regulate receptor activation

Our FRET sensor data indicate that the N- and C-termini of ICL3 have two different effects: the C-terminus maintains autoregulatory “closed” states that are disrupted by Vhh binding, while the N-terminus is important for the translation of Vhh binding to conformational changes in ICL3. To more directly infer how these sites influence ICL3’s conformation, we performed MD simulations of GRF-AAA and QDG-AAA β2AR mutants.

To characterize the ICL3 conformational ensemble from the all-atom MD simulation trajectories, we calculated inter-loop distances between ICL1, ICL2 and segments of ICL3 (see Methods), and used these distances as vectors for principal component analysis. The first principal component (PC1) captures the “closed” to “open” transition of the ICL3 conformational ensemble, wherein lower PC1 values constitute “closed” states and higher PC1 values constitute “open” states (Figure 2a, Supporting Figure 2a-d). There is a broad distribution of PC1 values, composed of three distinct populations for β2AR wild-type, GRF-AAA, and QDG-AAA. Each distribution is well described by a 3-component Gaussian Mixture Model (Supporting Figure 2e-g). We find two peaks centered around PC1=-25, corresponding to ICL3 “closed” conformations, and a third peak with PC1>0 corresponding to ICL3 “open” conformations (Figure 2b, Supporting Figure 2e-g). This latter population, composed of ICL3 “open” states, has pronounced differences between the conformational ensembles of the mutants. The GRF-AAA mutant is left-shifted compared to the wild-type, consistent with a comparatively “closed” conformational equilibrium, while the QDG-AAA mutant is right-shifted compared to the wild-type, indicating a shift towards “open” conformational states.

**Figure 2.**
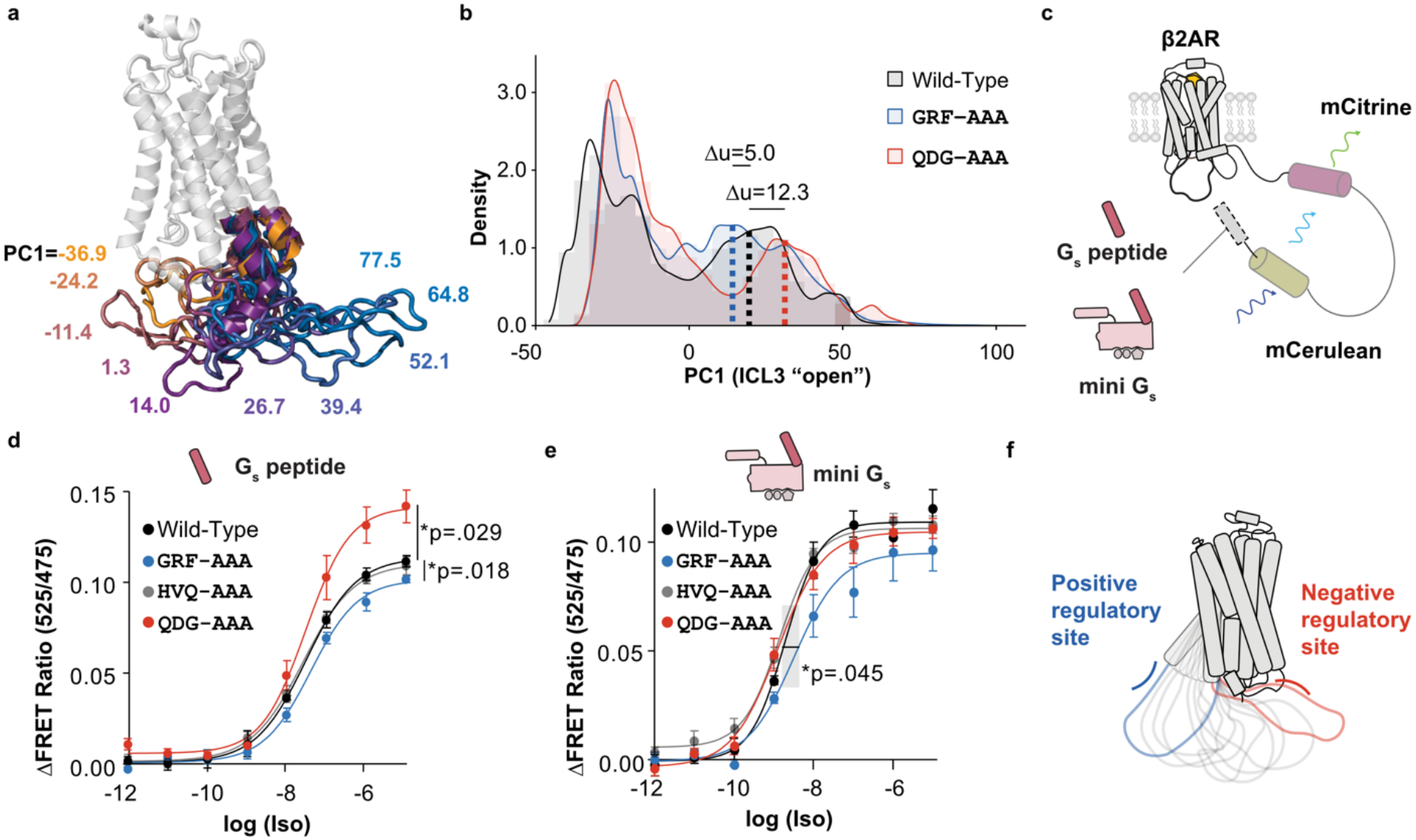
β2AR ICL3 contains two conformationally sensitive sites that differentially modulate receptor function. **a.** Representative structural snapshots of β2AR from MD simulations. Principal component 1 (PC1) captures the compaction (“closed”, PC1<0) and extension (“open”, PC1>0) of ICL3 with respect to the intracellular cavity. **b.** Distribution of PC1 values for β2AR wild-type, GRF-AAA mutant, and QDG-AAA mutant simulations. Δμ denotes the difference in the mean of the third Gaussian component, corresponding to the separation between the right-hand (“open” ICL3) peaks of the bimodal distributions (GRF-AAA vs. wild type, 95% confidence interval = 4.4–5.6; QDG-AAA vs. wild type, 95% confidence interval = 12.0-12.6). **c.** Schematic of β2AR FRET sensor, expressed in giant plasma membrane vesicles, used to measure agonist-induced interactions with either G_s_ peptide or mini G_s_. **d**. Isoproterenol induced changes in FRET (ΔFRET Ratio) for β2AR-G_s_-pep sensor (N=4 independent experiments). Statistical comparisons shown for the maximum ΔFRET Ratio of the wild-type sensor compared to either the GRF-AAA mutant or the QDG-AAA mutant are from one-way ANOVA followed by Tukey’s post-hoc significance test, where *indicates p<0.05 (F=16.3, p=1.6e-4, 12 degrees of freedom). Additional statistical comparisons shown in Supporting Figure 2h. **e.** Isoproterenol-induced changes in FRET (ΔFRET Ratio) for β2AR-miniG_s_ sensor (N=3 independent experiments for wild-type, N=4 independent experiments for other conditions). Statistical comparison shown for the EC_50_ of the ΔFRET Ratio of the wild-type sensor compared to the GRF-AAA mutant is from one-way ANOVA followed by Tukey’s post-hoc significance test, where *indicates p<0.05 (F=12.0, p=8.4e-4, 11 degrees of freedom). Additional statistical comparisons shown in Supporting Figure 2i. **f.** Model of β2AR ICL3 regulation, indicating roles of N-terminal site (positive regulatory site) and C-terminal site (negative regulatory site).

**Supporting Figure 2.**
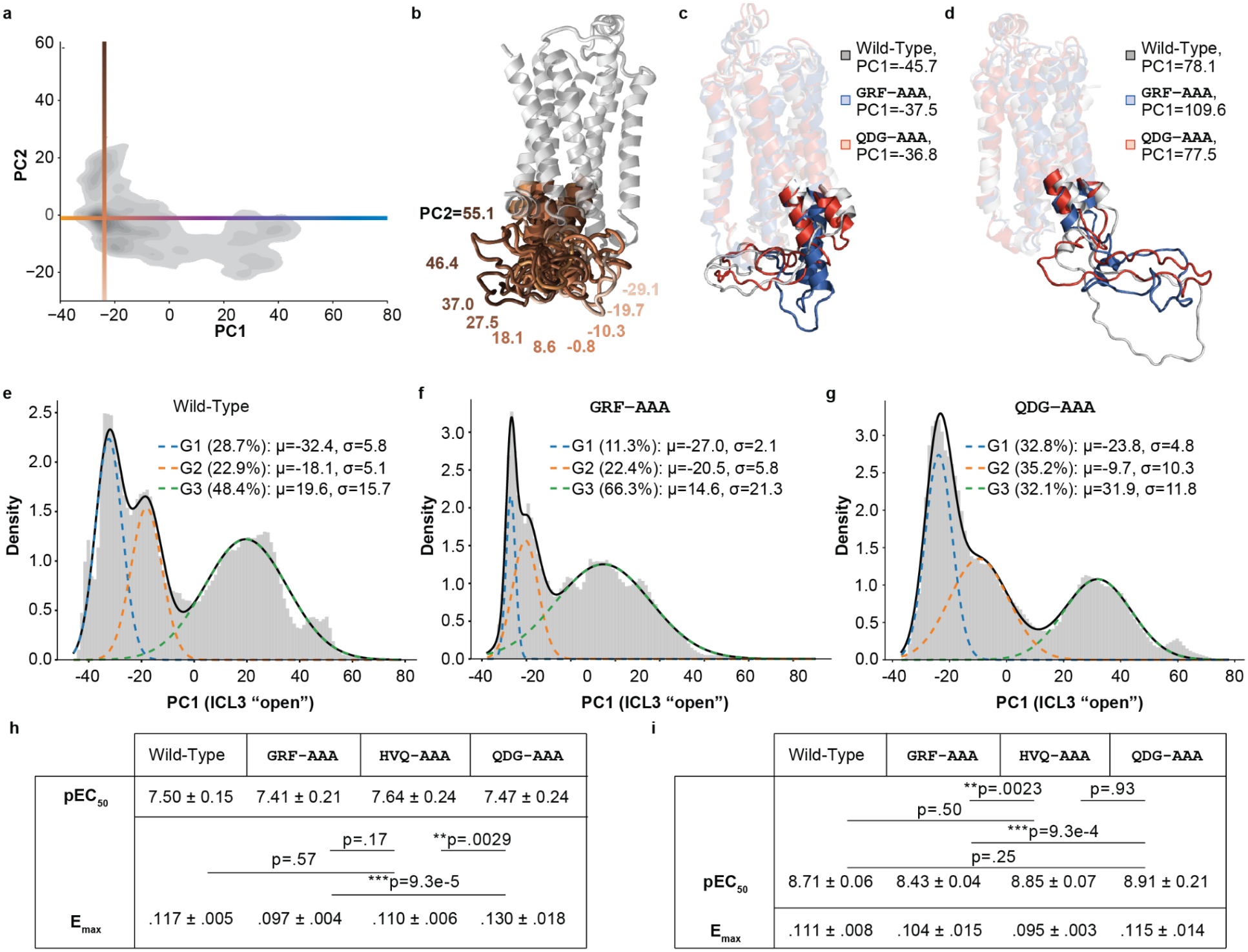
**a**. Plot of Principal Component 1 (PC1) and PC2 derived from PC analysis of inter-loop distances derived from MD simulations of the β2AR GRF-AAA and QDG-AAA mutants. Horizontal line indicates representative PC1 structural snapshots (Figure 2a), and vertical line indicates representative PC2 snapshots (Supplementary Figure 2b). **b**. Representative PC2 snapshots from β2AR MD simulations. At low PC1 values, PC2 values indicate relative ICL3 position over the cavity, where low PC2 values are positioned over ICL2, intermediate PC2 values positioned over ICL1, and high PC2 values are positioned over Helix 8 of the receptor. **c**. Representative snapshots of the minimum PC1 value and (**d**) maximum PC1 value derived from MD simulations of β2AR Wild-Type, GRF-AAA mutant, and QDG-AAA mutant. **e**. 3-Gaussian fits of the population density of PC1 distributions shown in Figure 2b for β2AR Wild-Type, (**f**) β2AR GRF-AAA mutant, and (**g**) β2AR QDG-AAA mutant. Percentage indicates fraction of total population under each Gaussian, µ indicates mean of Gaussian, and σ indicates standard deviation of Gaussian. **h.** Maximum response (E_max_) and half-maximal effective concentration (pEC_50_) of β2AR-G_s_ peptide FRET sensors (Figure 2d, N=4 independent experiments). Statistical comparisons shown for E_max_ are from one-way ANOVA followed by Tukey’s post-hoc significance test, where **indicates p<0.01 and *** indicates p<0.001 (F=16.3, p=1.6e-4, 12 degrees of freedom). **i.** E_max_ and pEC_50_ of β2AR-mini G_s_ FRET sensors (Figure 2e, N=3 independent experiments for wild-type, N=4 independent experiments for other conditions). Statistical comparisons shown for Emax are from one-way ANOVA followed by Tukey’s post-hoc significance test, where **indicates p<0.01 and *** indicates p<0.001 (F=12.0, p=8.4e-4, 11 degrees of freedom).

Based on the opposing effects of the N- and C-terminal sites on ICL3 conformation, we postulated that we would also see differential effects of each of these sites on β2AR activation and signaling effector coupling. Using vesiculated FRET-based biosensors that measure the interaction between β2AR and the α5 helix of G_s_ (G_s_ peptide, Figure 2c)^27^, the cognate G protein subtype for this receptor, we find that the β2AR (QDG-AAA)-G_s_ peptide interaction increases at saturating concentrations of the agonist isoproterenol relative to the wild-type β2AR (Figure 2d, Supporting Figure 2h).

This is consistent with our previous finding that C-terminal ICL3 residues regulate access of the G_s_ peptide to the effector binding site^4^. In contrast, we find that mutagenizing N-terminal ICL3 residues (GRF-AAA) decreases the β2AR-G_s_ peptide interaction at saturating agonist concentrations. Furthermore, the N-terminal ICL3 mutation decreases the half-maximal effective concentration (EC_50_) of the interaction between β2AR and mini G_s_, an engineered G protein mimetic^28^ that reports on allosteric coordination of G protein complex formation with the receptor (Figure 2e, Supporting Figure 2i)^29^. These data together suggest differential roles of the N- and C-termini of ICL3: the N-terminus promotes conformations of ICL3 that permit activation and signaling, while the C-terminus maintains conformations that restrict access to the signaling effector binding site (Figure 2f). We propose that ICL3 binders can leverage these properties to modulate receptor function.

### Selective modulation of signaling through Vhh affinity maturation

As the HEPN β2AR ICL3 captures key functional properties of ICL3, we reasoned that we could use it to create ICL3-targeted allosteric modulators. We began with VhhL5v4A as a parent clone based on its ability to modulate the conformation of HEPN β2AR ICL3 (Figure 1f-g) despite relatively weak affinity (Figure 1c). With β-AR HEPN ICL3s as antigens, we screened a library of VhhL5v4A variants using yeast cell surface display (Figure 3a). One round of magnetic selection demonstrated modest enrichment for HEPN β2AR ICL3 binding (Supporting Figure 3a). Our top clone, VhhH7 (Supporting Figure 3b), had a small but significant improvement in β2AR ICL3 binding affinity relative to VhhL5v4A (Figure 3b, Supporting Figure 3c-d), and no change in binding affinity for β1AR ICL3 (Supporting Figure 3e) or β3AR ICL3 (Supporting Figure 3f). We then used β-AR fusion constructs (Figure 3c) to assess modulatory capacity of VhhH7. VhhH7 fusion to β2AR, treated with saturating agonist, resulted in an increase in cAMP relative to VhhL5v4A or a β2AR only control (Figure 3d). In this assay format, VhhH7 fusion also had an increased FRET ratio compared to VhhL5v4A (Supporting Figure 3g,i), consistent with VhhH7’s enhanced binding affinity for β2AR ICL3 (Figure 3b). Fusion of both VhhH7 and VhhL5v4A to β3AR results in an increase in FRET ratio relative to a β3AR only control (Supporting Figure 3h,j), indicating a lack of subtype-specific binding. Despite a lack of binding specificity, fusion of VhhH7 to β3AR treated with saturating agonist fails to modulate cAMP (Figure 3e), indicating that VhhH7 is a β2AR selective modulator.

**Figure 3.**
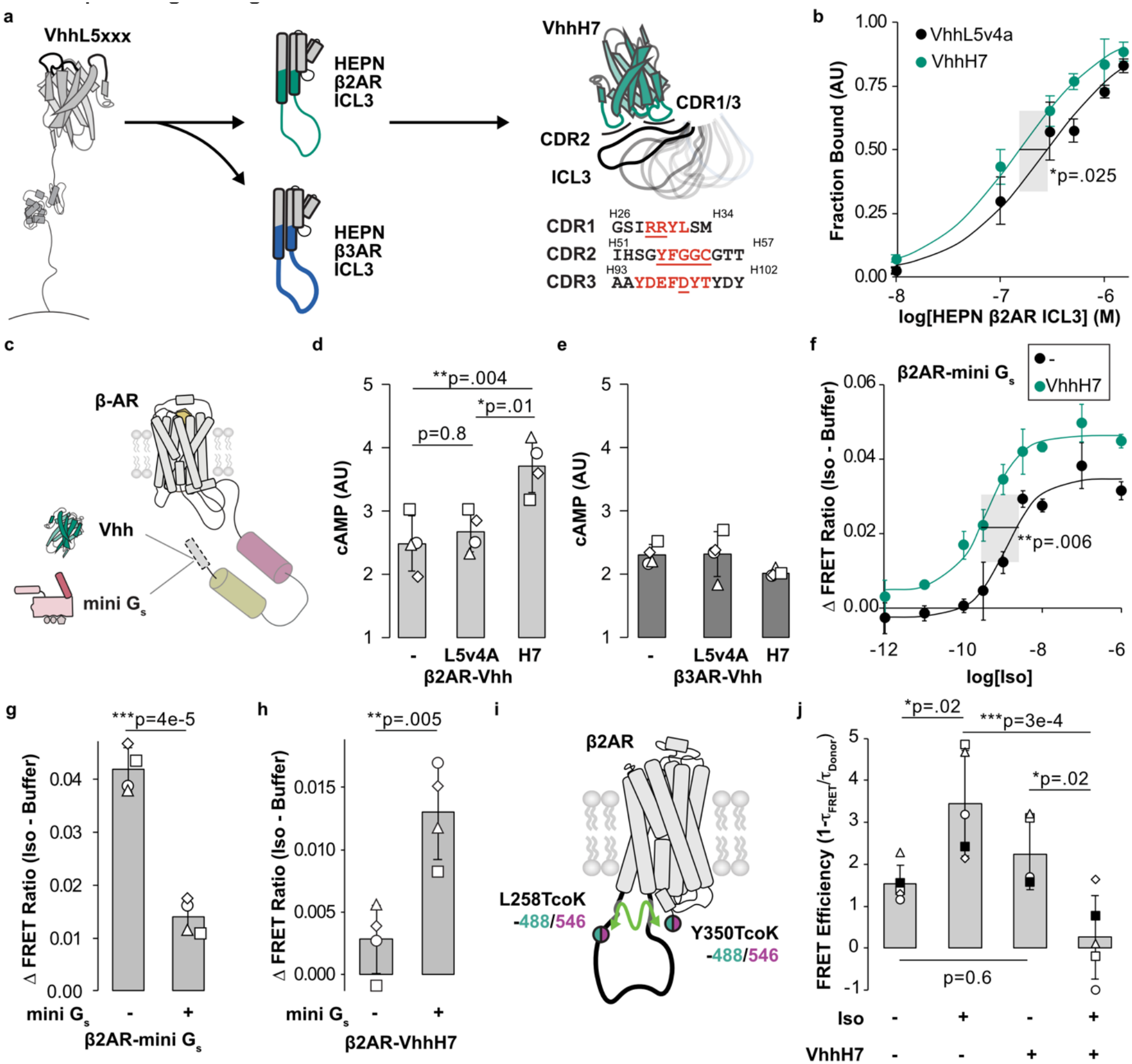
An optimized Vhh modulates β2AR activity through conformational stabilization of ICL3. **a.** Schematic of yeast-based affinity maturation scheme. Yeast were screened for binding to HEPN β2AR ICL3 and against HEPN β3AR ICL3, first by magnetic selection (Supporting Figure 3a) and then by a single clone flow cytometry binding assay (Supporting Figure 3b). Complementarity regions of VhhH7, the top clone from affinity maturation, shown. Underlined residues indicate mutagenized sites in the Vhh library, and residues in red indicate putative ICL3 interacting residues. **b.** Yeast-based flow cytometry HEPN β2AR ICL3 binding assay comparing VhhL5v4A (Parent, N=3, Kd=350±80 nM) versus matured VhhH7 (N=4, Kd=150±80nM). Points indicate mean ± standard error of mean for independent experiments. Curves indicate the fit of mean values. Statistical comparison shown from a student’s t-test, where * indicates p<0.05 (t=3.16, 5 degrees of freedom). **c.** Schematic of β-AR-fusion constructs for signaling (d-e) and FRET assays (f-h). Interaction between fused proteins is measured through an incorporated mCerulean/mCitrine FRET pair. **d.** cAMP response to β2AR-Vhh fusions treated with 10 µM isoproterenol (iso). Bars indicate mean ± standard deviation of 4 independent experiments. Statistical comparisons shown are from one-way ANOVA followed by Tukey’s post-hoc significance test, where * indicates p<0.05 and ** indicates p<0.01 (F=11.1, p=.003, 9 degrees of freedom). Expression level data in Supporting Figure 3i. **e.** cAMP response to β3AR-Vhh fusions treated with 10 µM iso compared by one-way ANOVA, F=2.2, p=0.2, 9 degrees of freedom). Bars indicate mean ± standard deviation of 4 independent experiments. Expression level data in Supporting Figure 3j. **f**. Iso dose-β2AR-miniG_s_ membrane FRET response comparing buffer only (pEC_50_=8.88±.08) to 1 µM VhhH7 (pEC_50_=9.60±.34). Points indicate mean ± standard error of mean, and curves indicate fit of mean points (N=4 independent experiments). Statistical comparison shown from a student’s t-test, where ** indicates p<0.01 (t=4.1, 6 degrees of freedom). **g.** FRET response of membranes containing β2AR-miniG_s_ to 100 µM iso, comparing buffer only to 20 µM miniG_s_. Bars indicate mean ± standard deviation of 4 independent experiments. Statistical comparison shown from a student’s t-test, where *** indicates p<0.001 (t=10.5, 6 degrees of freedom). **h.** FRET response of membranes containing β2AR-VhhH7 to 100 µM iso, comparing buffer only to 20 µM mini G_s_. Bars indicate mean ± standard deviation of 4 independent experiments. Statistical comparison shown from a student’s t-test, where ** indicates p<0.01 (t=-4.3, 6 degrees of freedom). **i.** Schematic of β2AR ICL3 conformational sensor expressed in cell membrane extracts. Sites in the ICL3 (258) and truncated C-terminus (350) are labeled with donor (AF488) and acceptor (AF546) fluorophores. FRET efficiency is measured by comparing the AF488 fluorescence lifetime of the sensor labeled with both fluorophores (**τ** FRET) to the sensor labeled with donor fluorophore alone (**τ** donor) **j.** FRET efficiency measurements of sensor treated with 100 µM iso and/or 1 µM VhhH7. Bars indicate mean ± standard deviation of 5 independent experiments. Statistical comparison shown from two-way ANOVA followed by Tukey’s post hoc test, where * indicates p<.05 and ** indicates p<.01 (F=22.1, p=2e-4, 16 degrees of freedom).

**Supporting Figure 3.**
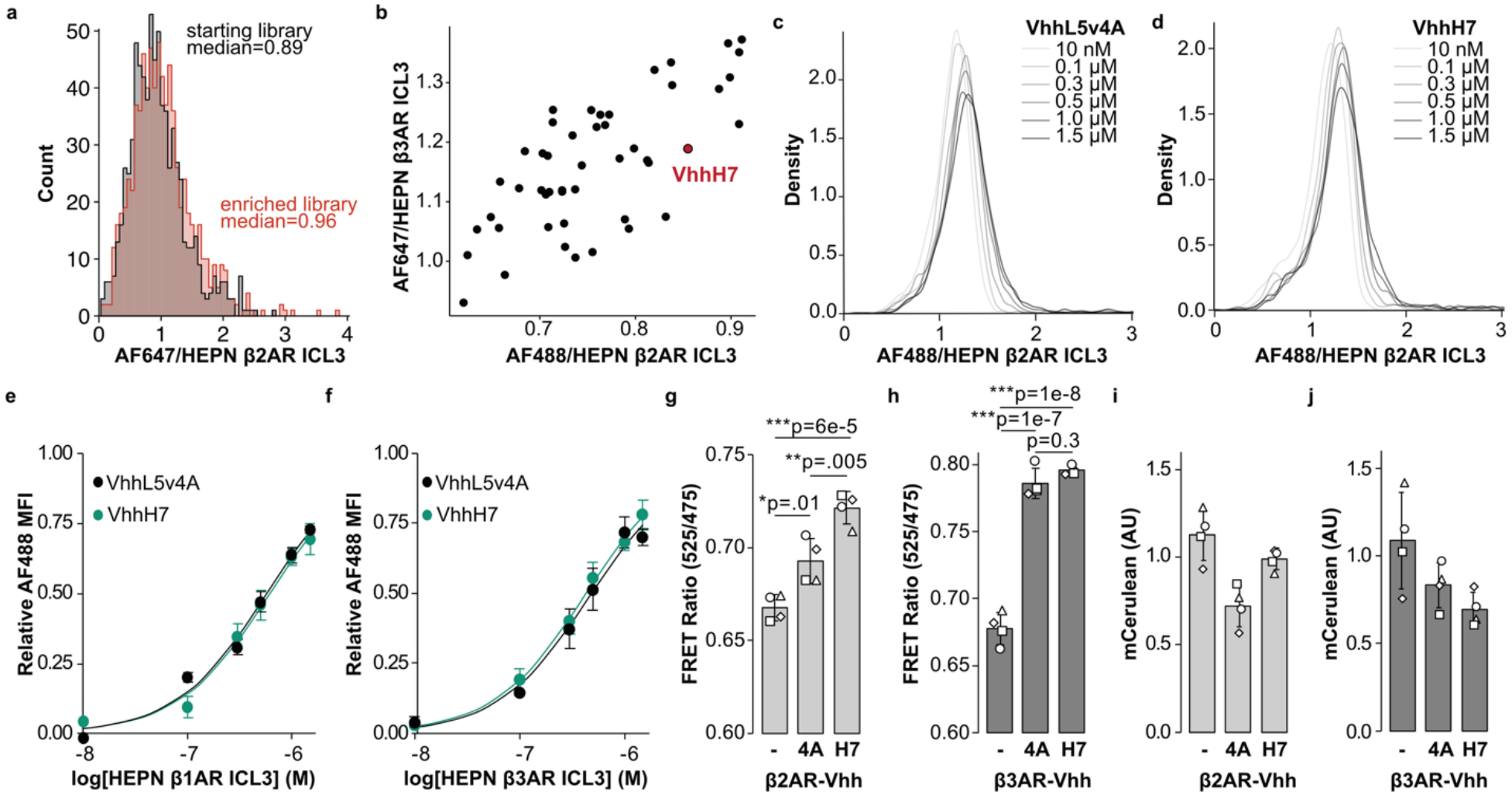
Supporting data for Figure 3. **a.** Representative density plot of yeast surface displayed Vhh library stained with Alexa Fluor 647 (AF647)-labeled HEPN β2AR ICL3 before (starting library, n=748 gated events) and after (enriched library n=781 gated events) magnetic selection. **b.** Median fluorescence intensity of 48 individual clonal yeast stained with AF488-labeled HEPN β2AR ICL3 and AF647 labeled HEPN β3AR ICL3. Each point represents ∼n=3500 (557-6223) gated events. **c.** Representative density plots of HEPN β2AR ICL3 binding to yeast expressing VhhL5v4A (n=1874-2228 events) and (**d**) VhhH7 (n=1225-1467 events) from Figure 2b. **e.** Yeast-based flow cytometry assay comparing VhhL5v4A (Kd=570±10 nM) versus matured VhhH7 (Kd=630±210nM) binding to HEPN β1AR ICL3, and **(f)** VhhL5v4A (Kd=520±190 nM) versus matured VhhH7 (Kd=450±160nM) binding to HEPN β3AR ICL3. Points indicate mean ± standard error of mean for N=3 independent experiments. Curves indicate the fit of mean values. **g.** Live cell basal FRET ratio of β2AR-Vhh fusion constructs (Figure 3d). Statistical comparisons shown are from one-way ANOVA followed by Tukey’s post-hoc significance test, where * indicates p<0.05, ** indicates p<0.01, and *** indicates p<0.001 (F=31.8, p=8e-5, 9 degrees of freedom). **h.** Live cell basal FRET ratio of β3AR-Vhh fusion constructs (Figure 3e). Statistical comparisons shown are from one-way ANOVA followed by Tukey’s post-hoc significance test, where *** indicates p<0.001 (F=234.1, p=2e-8, 9 degrees of freedom). **i.** mCerulean expression of β2AR-Vhh fusion constructs and **(j)** β3AR-Vhh fusion constructs shown in Figure 3d-e and Supporting Figure 3g-h.

To determine the mechanism of VhhH7 modulation of β2AR signaling, we assessed its influence on agonist-β2AR-G protein complex formation, using crude membrane preparations of a β2AR-mini G_s_ FRET sensor as a proxy for the full G protein. We found that in the presence of 1 µM VhhH7, the EC_50_ of the isoproterenol dose-FRET response is left shifted (Figure 3f), indicating more efficient formation of receptor-G protein signaling complex. Conversely, while a sufficient concentration of mini G_s_ (20 µM) quenches the β2AR-mini G_s_ FRET sensor response (Figure 3g), the FRET response of the β2AR-VhhH7 fusion is enhanced (Figure 3h). These complementary responses - miniG_s_ > β2AR-VhhH7 and VhhH7 > β2AR-mini G_s_ (Figure 3f) - suggest that VhhH7 stabilizes conformational states of the β2AR ICL3 that are compatible with active β2AR-G protein signaling complex formation.

We then used β2AR ICL3 FRET sensor (Figure 3i) to ascertain how VhhH7 influences ICL3 conformation in the context of the receptor. Consistent with our previous findings with this sensor^4^, treatment with agonist alone results in the sensor occupying “high FRET” intermediate states (Figure 3j). Although we are unable to detect a conformational change in this sensor with VhhH7 treatment alone, treatment with VhhH7 and agonist together results in a conformational change from “high FRET” observed in the agonist only condition to “low FRET”. This change is consistent with the ICL3 occupying “open” states compatible with G protein coupling^4^, which is in turn compatible with our findings that mini G_s_ and VhhH7 synergistically bind β2AR (Figure 3f,h). These data together show how β2AR ICL3 targeted Vhh act allosteric modulators of receptor signaling.

### Vhh discovery using HEPN ICL3

Given our success in using HEPN ICL3 to refine allosteric modulator function of a β2AR targeted Vhh, we sought to use HEPN ICL3 as an antigen to discover allosteric modulators of other GPCRs. As proof-of-concept, we targeted β3AR, a closely related subtype to β2AR with a distinct ICL3 sequence. We selected β3AR ICL3 binders from NbLib, a naïve yeast surface displayed Vhh library^30^, using HEPN β1-3AR ICL3 as antigens through magnetic and fluorescence selection (Figure 4a). After fluorescence selection, we had modest (<10%) enrichment for HEPN β3AR ICL3 binding (Supporting Figure 4a-d) and isolation of 6 unique Vhh sequences (Supporting Figure 4e). Several of the Vhh sequences were selected for enhanced cAMP signaling downstream of β3AR-Vhh fusion constructs (Supporting Figure 4f-h). Of these Vhh, Nb0.2 enhanced cAMP downstream of β3AR treated with saturating agonist (Figure 4b, Supporting Figure 4i), without influencing cAMP downstream of β1AR or β2AR under the same conditions (Figure 4c, Supporting Figure 4j). Despite the specific effect of Nb0.2 on β3AR activation, Nb0.2 interacts with both native β2AR and β3AR, as assessed by FRET measurement of β-AR-Nb0.2 fusion (Figure 4d). Nb0.2 also has a similar affinity for HEPN β1-3AR ICL3s (Supporting Figure 4k), indicating a disparity between specific binding and modulatory function of Nb0.2.

**Figure 4.**
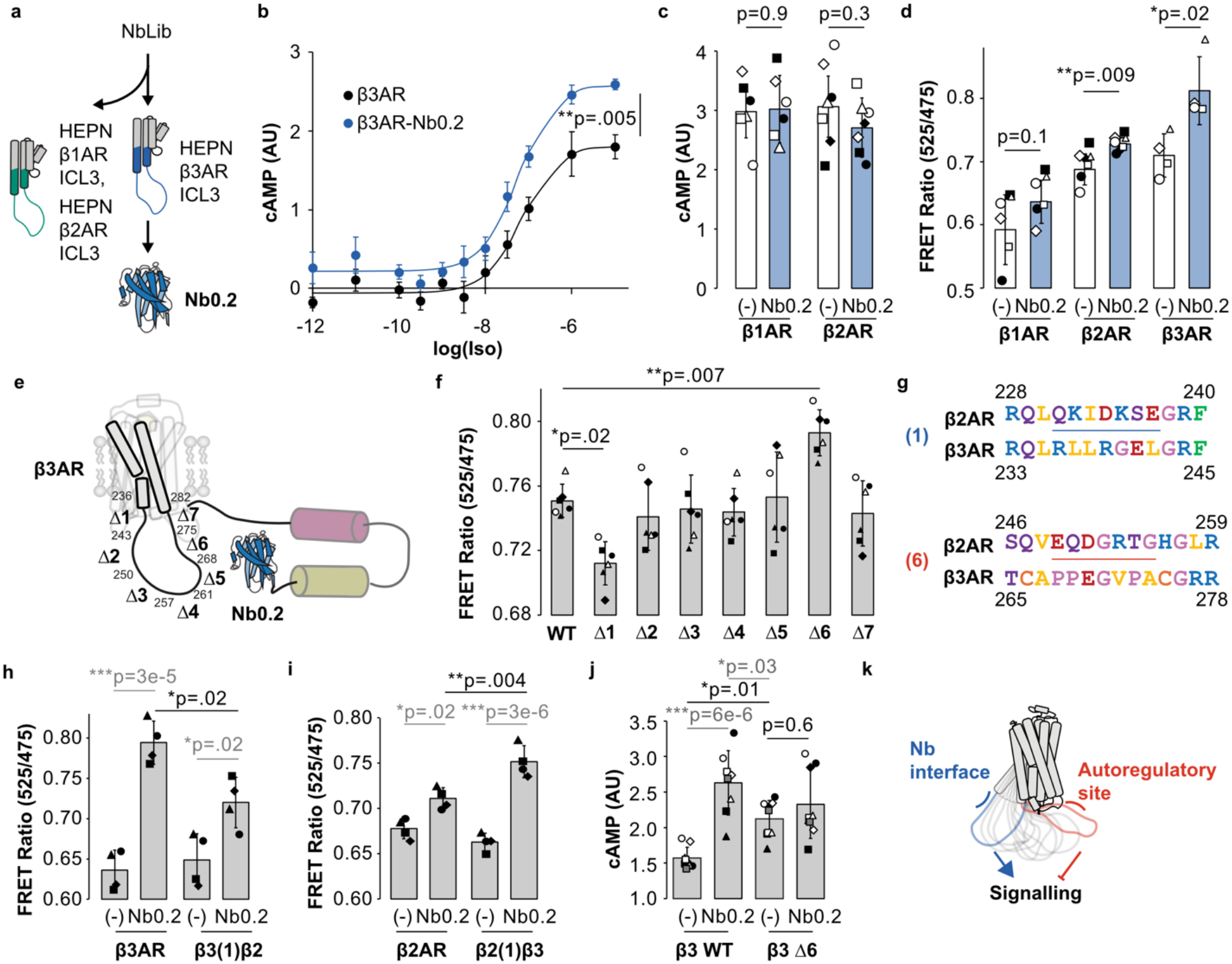
Discovery of a β3AR selective positive allosteric modulator Vhh. **a.** Simplified selection scheme from a näive yeast surface displayed Vhh library (NbLib). **b**. Iso dose - cAMP response of β3AR and β3AR-Nb0.2 fusion. Points indicate mean ± standard error of mean, and curves indicate fit of mean points (N=4 independent experiments). Statistical comparison shown from a student’s t-test, where ** indicates p<.01 (t=-4.2, 6 degrees of freedom). Expression level data in Supporting Figure 4j. **c.** cAMP response of β1-2AR (-) and β1-2AR-Nb0.2 fusions at 10 µM iso. Points indicate mean ± standard deviation, and curves indicate fit of mean points (β1AR, N=6 independent experiments; β2AR, N=7 independent experiments). Statistical comparisons shown from student’s t-tests (β1AR, t=-0.2, 10 degrees of freedom; β2AR, t=1.1, 12 degrees of freedom). Expression level data in Supporting Figure 4j. **d.** Live cell basal FRET ratio of β1-3AR control constructs (-) versus β1-3AR-Nb0.2 fusion constructs. Statistical comparisons shown from student’s t-tests (β1AR, N=6 independent experiments, t=-1.6, 10 degrees of freedom; β2AR, N=7 independent experiments, t=-3.1, 12 degrees of freedom, β3AR, N=4 independent experiments, t=- 3.3, 6 degrees of freedom). **e.** Schematic of β3AR-Nb0.2 fusion with locations of sequential deletions in the ICL3 region shown. **f.** Live cell basal FRET ratio of β3AR-Nb0.2 fusion constructs. Bars indicate mean ± standard deviation from N=6 independent experiments. WT indicates wild-type β3AR. Statistical comparisons shown from one-way ANOVA followed by Tukey’s post-hoc significance test, where * indicates p<0.05 and ** indicates p<0.01 (F=8.5, p=2e-6, 40 degrees of freedom). **g.** β3AR ICL3 sequence of the Δ1 region and Δ6 region, with corresponding β2AR sequence for comparison. The sequences underlined for region (1) were swapped in the β3(1)β2 (Figure 4h) and β3(1)β2 (Figure 4i) chimeras. **h.** Live cell basal FRET ratio of β3AR wild-type and β3(1)β2AR chimera, control constructs (-) versus Nb0.2 fusion constructs. Bars indicate mean ± standard deviation from N=4 independent experiments. Statistical comparisons shown from two-way ANOVA followed by Tukey’s post-hoc significance test, where * indicates p<0.05 and *** indicates p<0.001 (F=8.9, p=.01, 12 degrees of freedom). **i.** Live cell basal FRET ratio of β2AR wild-type and β2(1)β3AR chimera, control constructs (-) versus Nb0.2 fusion constructs. Bars indicate mean ± standard deviation from N=4 independent experiments. Statistical comparisons shown from two-way ANOVA followed by Tukey’s post-hoc significance test, where * indicates p<0.05, ** indicates p<0.01, and *** indicates p<0.001 (F=18.2, p=.001, 12 degrees of freedom). **j.** cAMP response at 10 µM iso of β3AR WT versus β3AR Δ6 mutant, control constructs (-) versus Nb0.2 fusions. Bars indicate mean ± standard deviation from N=8-9 independent experiments. Statistical comparisons shown from two-way ANOVA followed by Tukey’s post-hoc significance test, where * indicates p<0.05 and *** indicates p<0.001 (F=12.3, p=.001, 31 degrees of freedom). Expression level data in Supporting Figure 4m. **k.** Proposed mechanism of allosteric modulation by Nb0.2. Nb0.2 binds at the N-terminus of ICL3, releasing autoregulatory constraints at the C-terminus of ICL3, which increases β3AR signaling activity.

**Supporting Figure 4.**
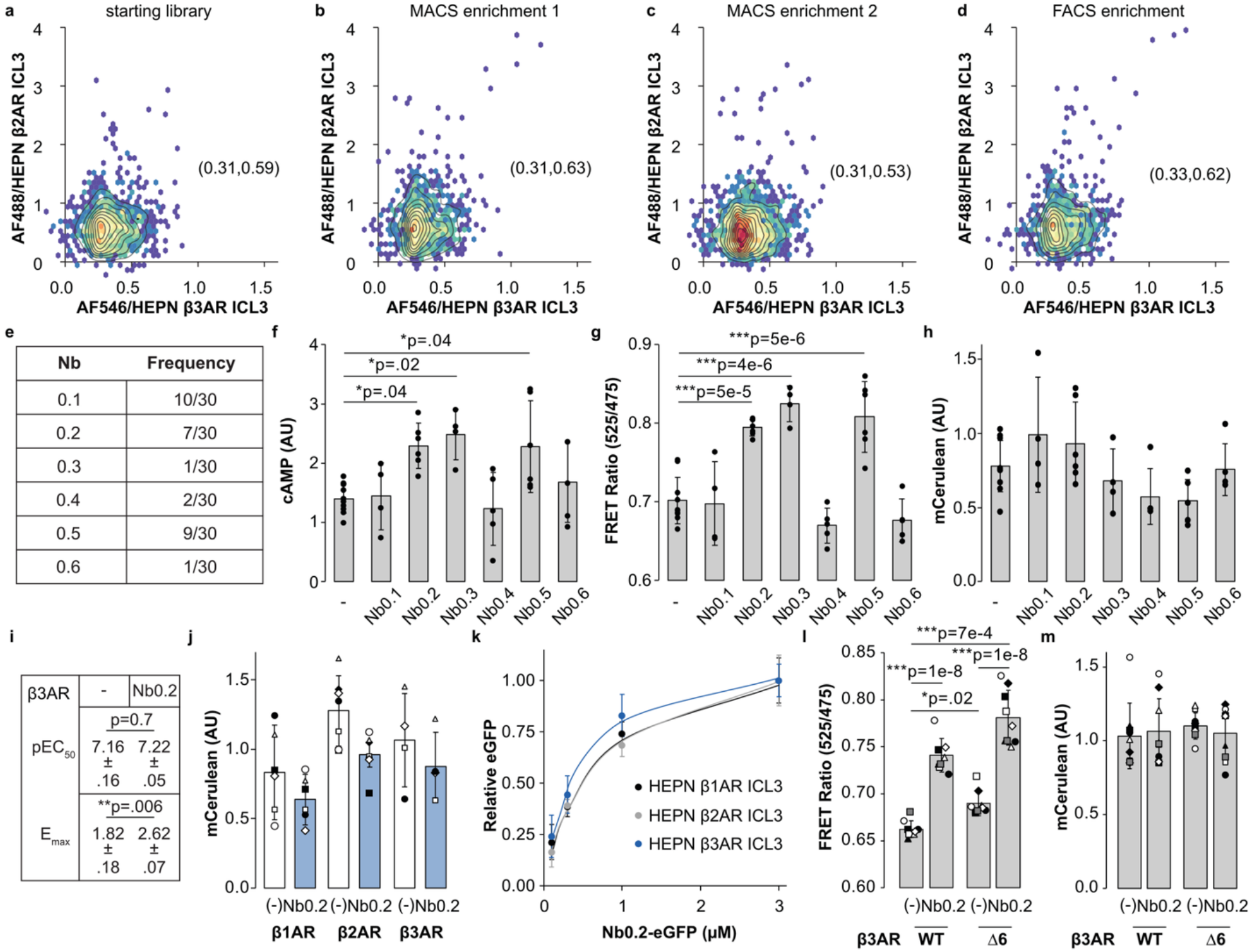
Supporting data for Figure 4. **a-d.** Representative flow cytometry plots after each round of selection (a, starting library (NbLib) - 7.7% HA-647 positive, 1178 events; b, magnetic-activated cell sorting (MACS) round 1-6.8% HA-647 positive, 1049 events; c, MACS round 2-12.4% HA-647 positive, 1981 events; d, fluorescence-activated cell sorting (FACS)-6.3% HA-647 positive, 975 events). Coordinates indicate the median fluorescence intensity in the Alexa Fluor 546 (AF546) (HEPN β3AR ICL3) and Alexa Fluor 488 (AF488) (HEPN β2AR ICL3) channels. **e.** enrichment of Vhh from harvesting 30 individual yeast clones after FACS. **f.** cAMP response at 10 µM iso, **(g)** Live cell basal FRET ratio, and **(h)** mCerulean expression of β3AR control (-) (N=10), Nb0.1 (N=4), Nb0.2 (N=6), Nb0.3 (N=4), Nb0.4 (N=5), Nb0.5 (N=6), and Nb0.6 (N=5). Bars indicate mean ± standard deviation from independent experiments. Statistical comparisons shown from one-way ANOVA followed by Tukey’s post-hoc significance test, where * indicates p<0.05 and *** indicates p<0.001 (g-F=5.1, p=8e-4, 33 degrees of freedom, h-F=23.0, p=2e-10, 33 degrees of freedom). **i.** pEC_50_ and E_max_ values from β3AR (-) versus β3AR-Nb0.2 cAMP signaling assay (Figure 4b). Statistical comparisons shown from student’s t-tests (pEC_50_: t=0.3, 6 degrees of freedom; E_max_: t=-4.2, 6 degrees of freedom) **j.** mCerulean expression level of constructs in Figure 4b-c. Bars indicate mean ± standard deviation from N=4-7 independent experiments. **k.** Immunoabsorbent HEPN β1AR ICL3 (N=5, Kd=.7 µM), HEPN β2AR ICL3 (N=5, Kd=.8 µM), HEPN β3AR ICL3 (N=4, Kd=.5 µM) binding assay of eGFP-tagged Nb0.2. Values are plotted relative to the mean signal of independent experiments. Points indicate mean ± standard error of mean, and lines indicate fit of the mean data. **l.** Live cell basal FRET ratio, and **(m)** mCerulean expression of β3AR wild-type (WT) and β3AR Δ6 mutant, control constructs (-) versus Nb0.2 fusions. Bars indicate mean ± standard deviation from N=8-9 independent experiments. Statistical comparisons shown from two-way ANOVA followed by Tukey’s post-hoc significance test, where * indicates p<0.05 and *** indicates p<0.001 (F=1, p=.3, 31 degrees of freedom).

We further investigated the mechanism for Nb0.2’s β3AR subtype-selective modulation of cAMP signaling. To discern the binding site of Nb0.2, we performed scanning deletion mutagenesis of the β3AR ICL3 sequence (Figure 4e). Two of these mutants modulated the basal FRET ratio of the β3AR-Nb0.2 fusion construct in live cells relative to the wild-type β3AR: the most N-terminal deletion (Δ1) and a C-terminal deletion (Δ6) (Figure 4f). The sequence removed from the β3ARΔ1 mutant corresponds to a site in β2AR with similar sequence properties, flanked by identical residues (Figure 4g). Swapping the residues from this region from β2AR into β3AR decreases the basal β3AR-Nb0.2 FRET ratio (Figure 4h), while swapping residues from this region from β3AR into β2AR increases the β2AR-Nb0.2 FRET ratio (Figure 4i). These data indicate that this N-terminal site is important for the β3AR-Nb0.2 interaction.

On the opposing end of the β3AR ICL3 sequence (Δ6), there is a corresponding, but divergent, sequence in the β2AR ICL3 that is responsible for receptor autoregulation (Figure 2, Figure 4g). In the absence of Nb0.2, the β3AR Δ6 mutant increases the basal FRET ratio of the β3AR control, obfuscating the increase in basal FRET seen with Nb0.2 (Supporting Figure 4l). However, the β3AR Δ6 mutation increases cAMP downstream of β3AR at saturating agonist concentrations (Figure 4j), suggesting that the sequence removed from β3AR Δ6 acts as an autoregulatory site. Furthermore, the increased signaling downstream of the β3AR Δ6 mutant is insensitive to Nb0.2 fusion. These data support a mechanism of action for Nb0.2 that is like β2AR Vhh, whereby Nb0.2 binding at the N-terminus of the β3AR ICL3 releases autoregulatory constraints at the C-terminus of ICL3 (Figure 4k).

### Vhh modulators of β2AR or β2AR mediate differential signaling outcomes

Nb0.2 and VhhH7 share similar properties in terms of non-specifically binding to β-AR subtypes but specifically modulating signaling downstream of β3AR and β2AR respectively. We postulated that these Vhh have receptor subtype-specific effects on ICL3 conformation. To test this hypothesis, we determined how Nb0.2 and VhhH7 influence the conformation of β-AR ICL3s in the HEPN ICL3 format (Figure 5a), using the FRET-based approach we used to characterize HEPN β2AR ICL3 (Figure 1f-g).

**Figure 5.**
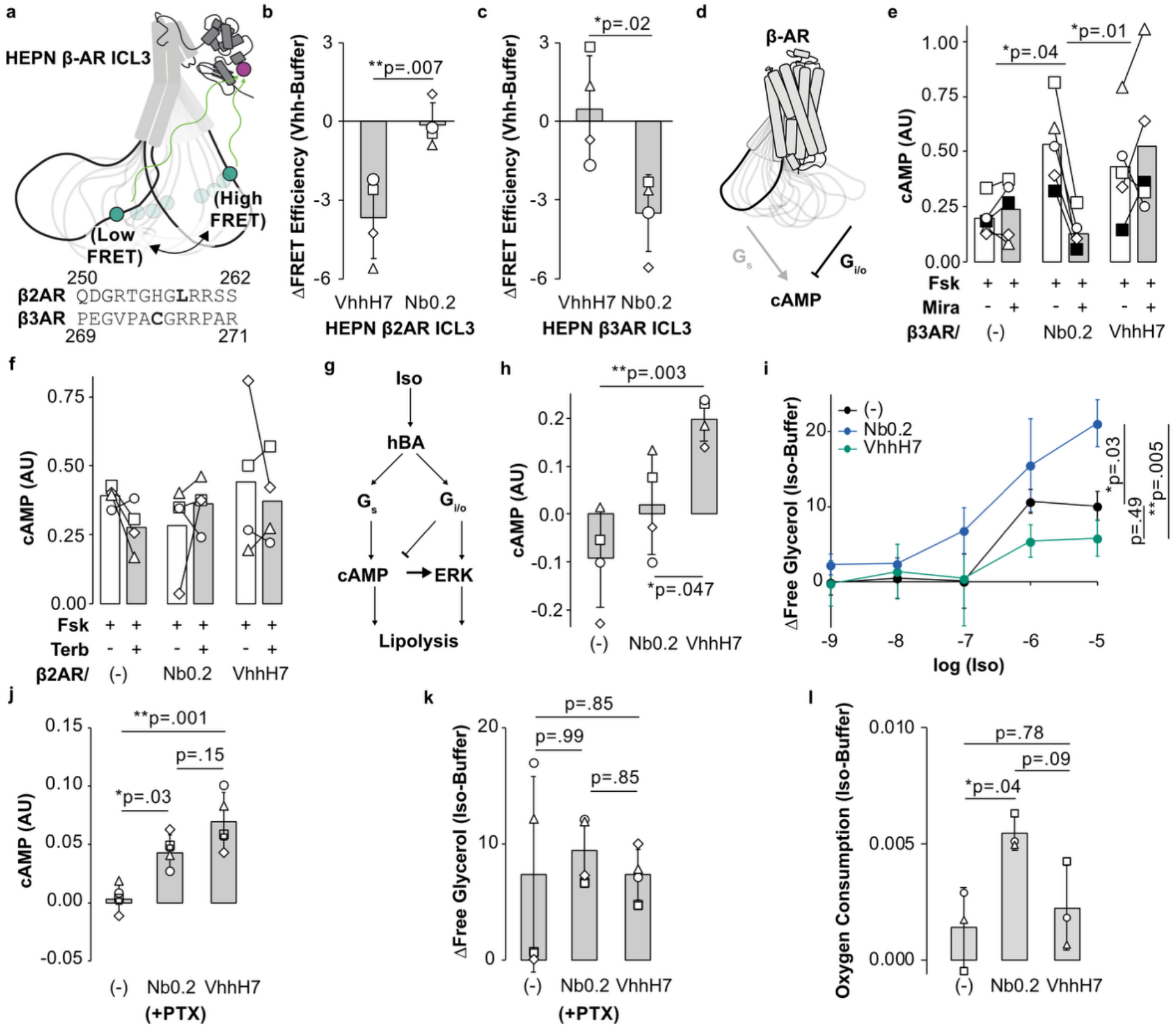
Subtype-specific conformational effects by ICL3 binding Vhh yield differential outcomes of β-AR activation. **a.** Schematic of HEPN β-AR ICL3 conformational sensors. Assay determines if treatment with Vhh leads to a change in FRET efficiency. Bottom, sub-segment of β2AR and β3AR ICL3 sequences. Bold indicates residues mutagenized to AzF and labeled with DBCO-AF488. **b.** Change in FRET efficiency in HEPN β2AR ICL3 or **(c)** HEPN β3AR ICL3 upon treatment with 1 µM VhhH7 or Nb0.2. Bars indicate mean ± standard deviation of N=4 independent experiments. Statistical comparisons shown from student’s t-tests, where * indicates p<0.05 and ** indicates p<0.01 (HEPN β2AR ICL3, t=-4.0, 6 degrees of freedom; HEPN β3AR ICL3, t=3.1, 6 degrees of freedom). **d.** Schematic of β-AR G protein signaling. β2AR and β3AR primarily signal through G_s_ but secondarily signal through G_i/o_ which has an opposing effect on cAMP. Figures 5e and 5f are collected in a G_s_-null background. **e.** cAMP downstream of β3AR-mCitrine (-), β3AR-mCitrine and Nb0.2-mCerulean-CAAX co-transfection (Nb0.2), or β3AR-mCitrine and VhhH7-mCerulean-CAAX co-transfection (VhhH7). Cells treated with 10 µM forskolin (fsk) or 10 µM fsk and 10 µM mirabegron (mira). Bars indicate mean ± standard deviation of N=5 independent experiments; connected points indicate the change in signal mediated by mira (1-(fsk+mira)/(fsk)) for each independent experiment. Statistics shown are comparing the change in signal mediated by mirabegron of each condition by one-way ANOVA followed by Tukey’s post-hoc significance test, where * indicates p<0.05 (F=6.6, p=.01, 12 degrees of freedom). Expression level data in Supporting Figure 5d. **f.** cAMP downstream of β2AR-mCitrine (-), β2AR-mCitrine and Nb0.2-mCerulean-CAAX co-transfection (Nb0.2), or β2AR-mCitrine and VhhH7-mCerulean-CAAX co-transfection (VhhH7). Cells treated with 10 µM fsk or 10 µM fsk and 10 µM terbutaline (terb). Bars indicate mean ± standard deviation of N=4 independent experiments; connected points indicate the change in signal mediated by terbutaline (1-(fsk+terb)/(fsk)) for each independent experiment. Expression level data in Supporting Figure 5f. **g.** Schematic of isoproterenol (iso) activation of human brown adipocytes (hBA). **h**. cAMP downstream of untransfected hBA (-), hBA transfected with Nb0.2-mCerulean-CAAX (Nb0.2), or hBA transfected with VhhH7-mCerulean-CAAX (VhhH7), treated with 10 µM iso. Bars indicate mean ± standard deviation from N=4 independent experiments. Statistical comparison shown from one-way ANOVA followed by Tukey’s post-hoc significance test, where * indicates p<0.05 and ** indicates p<0.01 (F=10.9, p=.004, 9 degrees of freedom). **i.** Free glycerol released downstream of untransfected hBA (-), hBA transfected with Nb0.2-mCerulean-CAAX (Nb0.2), or hBA transfected with VhhH7-mCerulean-Caax (VhhH7) treated with increasing concentrations of iso. Points indicate mean ± standard error of mean (N=4 independent experiments). Statistical comparison shown is of the 10 µM iso datapoints from one-way ANOVA followed by Tukey’s post-hoc significance test, where * indicates p<0.05 (F=9.7, p=.006, 9 degrees of freedom). **j.** cAMP and (**k)** free glycerol released downstream of pertussis toxin (PTX) treated hBA that were untransfected (-), transfected with Nb0.2-mCerulean-CAAX (Nb0.2), or transfected with VhhH7-mCerulean-CAAX (VhhH7) and stimulated with 10 µM iso. Bars indicate mean ± standard deviation from N=4 independent experiments. Statistical comparisons shown from one-way ANOVA followed by Tukey’s post-hoc significance test, where * indicates p<0.05 and ** indicates p<0.01 (j: F=13.8, p=.002, 9 degrees of freedom, k: F=0.2, p=0.8, 9 degrees of freedom). **l.** 10 µM iso stimulated respiration downstream of primary subcutaneous adipocytes that were untransfected (-), transfected with Nb0.2-mCerulean-CAAX (Nb0.2), or transfected with VhhH7-mCerulean-CAAX (VhhH7). Bars indicate mean ± standard deviation from N=3 independent experiments. Statistical comparisons shown from one-way ANOVA followed by Tukey’s post-hoc significance test, where * indicates p<0.05 (F=6.1, p=.04, 6 degrees of freedom).

**Supporting Figure 5.**
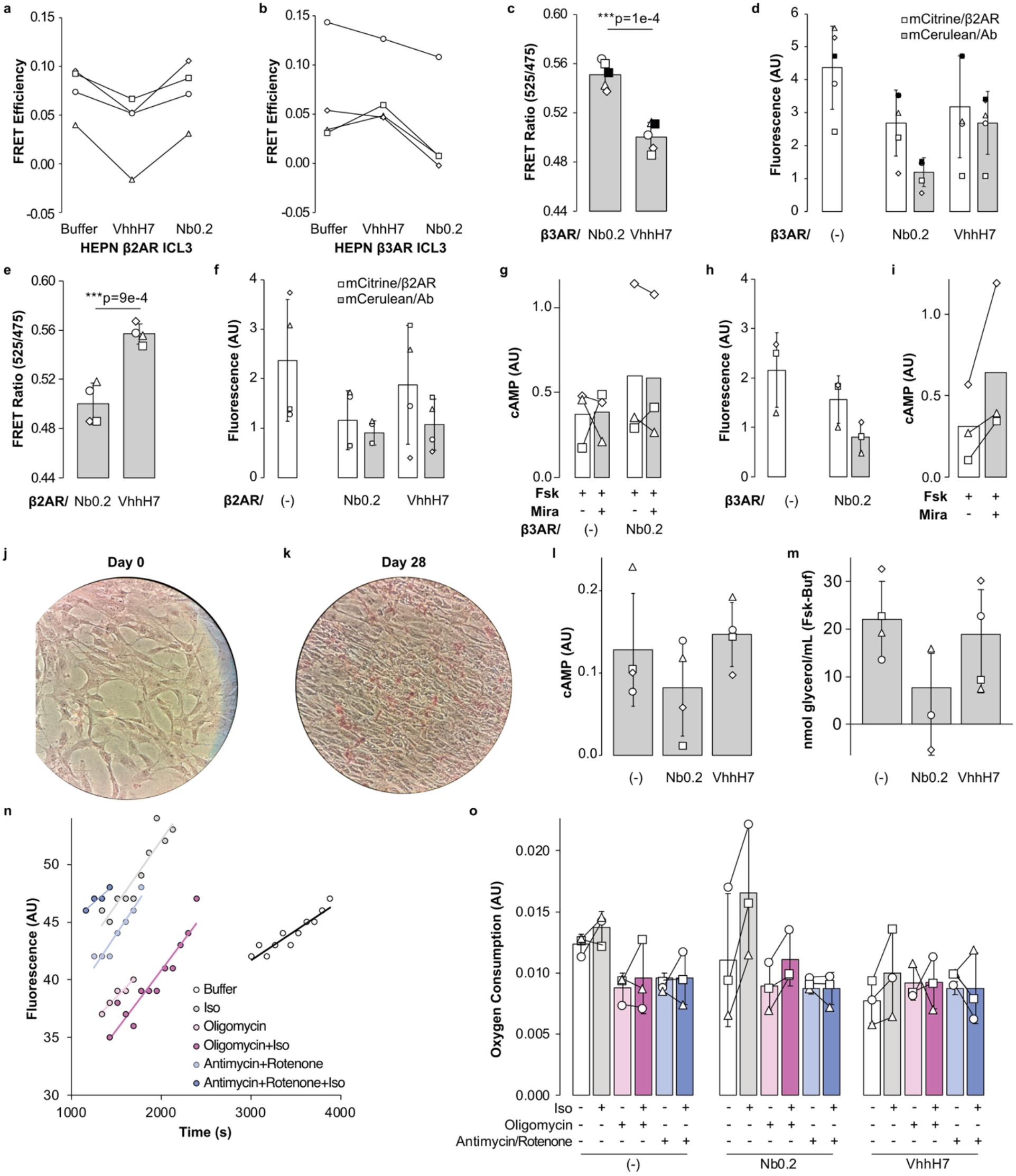
Supporting data for Figure 5. **a.** FRET efficiency values for Buffer, 1 µM VhhH7, and 1 µM Nb0.2 treatment of HEPN β2AR ICL3 FRET sensor and (**b**) HEPN β3AR ICL3 FRET sensor. Connected points indicate independent experiments. **c.** Live cell basal FRET Ratio (525/475) of β3AR-mCitrine/Vhh-mCerulean-CAAX co-transfection and **(d)** fluorescence measurements from experiment shown in Figure 5e. Bars indicate mean ± standard deviation of N=4 independent experiments. Statistical comparison shown from student’s t-test where *** indicates p<0.001 (t=6.1, 6 degrees of freedom. **e.** Live cell basal FRET Ratio (525/475) of β2AR-mCitrine/Ab fragment-mCerulean-CAAX co-transfection and **(f)** fluorescence measurements from experiment shown in Figure 5f. Bars indicate mean ± standard deviation of N=5 independent experiments. Statistical comparison shown from student’s t-test where *** indicates p<0.001 (t=7.0, 8 degrees of freedom). **g.** cAMP downstream of pertussis toxin treated β3AR-mCitrine (-) or β3AR-mCitrine and Nb0.2-mCerulean-CAAX co-transfection (Nb0.2). Cells treated with 10 µM fsk or 10 µM fsk and 10 µM mira. **h.** Corresponding fluorescence measurements from experiment shown (**g**). **i.** cAMP downstream of untransfected cells treated with 10 µM fsk or 10 µM fsk and 10 µM mira. Bars indicate mean ± standard deviation of N=3 independent experiments. **j.** Representative image of immortalized brown preadipocytes before differentiation procedure (Day 0). And **(k)** after differentiation, before transfection and functional assays (Day 28). **i.** cAMP downstream of untransfected hBA (-), hBA transfected with Nb0.2-mCerulean-CAAX (Nb0.2), or hBA transfected with VhhH7-mCerulean-Caax (VhhH7), treated with 10 µM fsk. Bars indicate mean ± standard deviation from N=4 independent experiments. **m.** Free glycerol released downstream of untransfected hBA (-), hBA transfected with Nb0.2-mCerulean-CAAX (Nb0.2), or hBA transfected with VhhH7-mCerulean-Caax (VhhH7) treated with 10 µM fsk. Bars indicate mean ± standard deviation (N=3 independent experiments for Nb0.2, N=4 independent experiments for (-) and VhhH7). **n.** Representative fluorescence over time traces of Nb0.2 transfected condition from respiration assay shown in Figure 5l. Oxygen consumption values are derived from the slope of fluorescence increases. **o.** Cellular respiration downstream of primary subcutaneous adipocytes that were untransfected (-), transfected with Nb0.2-mCerulean-CAAX (Nb0.2), or transfected with VhhH7-mCerulean-CAAX (VhhH7). Bars indicate mean ± standard deviation from N=3 independent experiments. Cells were treated with iso, a combination of rotenone and antimycin to measure non-mitochondrial respiration, and oligomycin to measure proton leak.

VhhH7 caused a decrease in FRET efficiency of the HEPN β2AR ICL3 sensor relative to Nb0.2 (Figure 5b, Supporting Figure 5a), matching the conformational response of its parent clone VhhL5v4A (Figure 1g). We also created a FRET sensor for β3AR HEPN ICL3, labeling a position in the β3AR ICL3 (275) that is in a similar position in the C-terminus of ICL3 that is labeled in the HEPN β2AR ICL3 sensor (258) (Figure 5a). In this sensor, Nb0.2 decreased FRET efficiency relative to VhhH7 (Figure 5c, Supporting Figure 5b). We conclude that the conformational specificity, demonstrated in these data, is the source of specific modulation of signaling by Nb0.2 and VhhH7.

β2AR and β3AR, the targets of VhhH7 and Nb0.2 respectively, signal through the stimulatory G protein (G_s_) and inhibitory G protein (G_i/o_) subtypes (Figure 5d)^31,32^. As ICL3s of different GPCR subtypes have demonstrated effects on the specificity of G protein coupling to the receptor^33^, we questioned whether VhhH7 or Nb0.2 influence G protein signaling specificity. In a G_s_ knockout cell line^34^, β3AR mediated inhibition of forskolin by the selective agonist mirabegron^37^ was enhanced by co-transfecting the receptor with Nb0.2 tagged with a palmitoylation sequence (CAAX)^36^, relative to a β3AR control or β3AR/VhhH7-CAAX co-transfection (Figure 5e, Supporting Figure 5c-d).

While we observe moderate inhibition of forskolin-mediated cAMP accumulation downstream of β2AR treated with the selective agonist terbutaline^35^ (Figure 5e, Supporting Figure 5c-d), we failed to observe any changes in β2AR-mediated forskolin inhibition in the presence of VhhH7 or Nb0.2. The Nb0.2 effect on β3AR was lost upon treatment with pertussis toxin, indicating a G_i/o_-specific effect (Supporting Figure 5g-i). The G_i/o_-mediated decrease in cAMP seen here, combined with the increase in cAMP observed downstream of β3AR-Nb0.2 fusion (Figure 4b), indicate that Nb0.2 non-selectively enhances G protein signaling downstream of β3AR.

Adrenergic activation of brown adipose tissue has been shown to stem from stimulation of cAMP downstream of G_s_, as well as stimulation of ERK signaling downstream of G_s_ and G_i/o_ (Figure 5g). However, the G_i/o_ component of this process is cell line and source dependent^32,38,39^. Further convoluting this activation cascade, in human adipocytes this process stems from a combination of β-AR subtypes^40–42^. We surmised that the pharmacological properties of our Vhh, either enhanced β2AR-G_s_ activation stemming from VhhH7, or non-G protein selectively enhanced β3AR signaling activity stemming from Nb0.2, could be leveraged to enhance activation in a human derived brown adipocyte model^43^ (Supporting Figure 5j-m). VhhH7-CAAX transfection increases isoproterenol-stimulated cAMP signaling in human brown adipocytes (Figure 5h), while Nb0.2 transfection has no influence on cAMP relative to an untransfected control. Despite this lack of a cAMP effect, Nb0.2-CAAX transfection increased isoproterenol-stimulated lipolysis in the same cell line relative to an untransfected control or VhhH7-CAAX transfection (Figure 5i). When the adipocytes were treated with pertussis toxin, we observed isoproterenol-stimulated cAMP accumulation in Nb0.2 transfected cells above level of untransfected controls (Figure 5j) but did not observe differential isoproterenol-stimulated lipolysis (Figure 5k). These data collectively demonstrate that selective activation of either the β2AR or β3AR subtypes, mediated by conformational stabilization of ICL3 by Vhh, leads to distinct cellular signaling responses that can potentially stimulate differential metabolic outcomes. To further assess this, we transfected Vhh into primary human subcutaneous adipocytes. Transfection of Nb0.2 led to an increase in isoproterenol-stimulated cellular respiration in these cells, relative to untransfected cells (Figure 5l, Supporting Figure 5n-o). The observed metabolic activation of adipocytes by Nb0.2 provides proof-of-principle for targeting the β3AR ICL3 for metabolic diseases.

### Leveraging ICL3 sequence heterogeneity for GPCR subtype-selective modulation

Our data with β2AR and β3AR demonstrate that the N- and C-terminal regions of ICL3 have complementary roles in modulation of receptor activity (Figure 6a). The N-terminus of either ICL3 is sensitive to binding by Vhh (Supporting Figure 1f-g, Figure 4f-i), whereas the C-terminus is sensitive to G protein coupling (Figure 2d) and downstream signaling (Figure 4j). In isolation, the N-terminal site is moderately specific in terms of sequence similarity across adrenoreceptors, with the C-terminal site displaying greater disparity in sequence (Figure 6b). This pattern is preserved across subfamilies of GPCRs with a sufficient length of ICL3 to span these sites (Figure 6c-d). By the same sequence specificity metric, either of the ICL3 sites are receptor subtype specific in comparison to the orthosteric ligand binding pocket^44^, as well as structurally characterized allosteric sites spanning the GPCR fold (Supporting Figure 6a-b). Given that both N- and C-terminal sites are necessary for signaling modulation by β-AR targeted Vhh, we propose that the combination of these sites provides the specificity for Vhh modulation.

**Figure 6.**
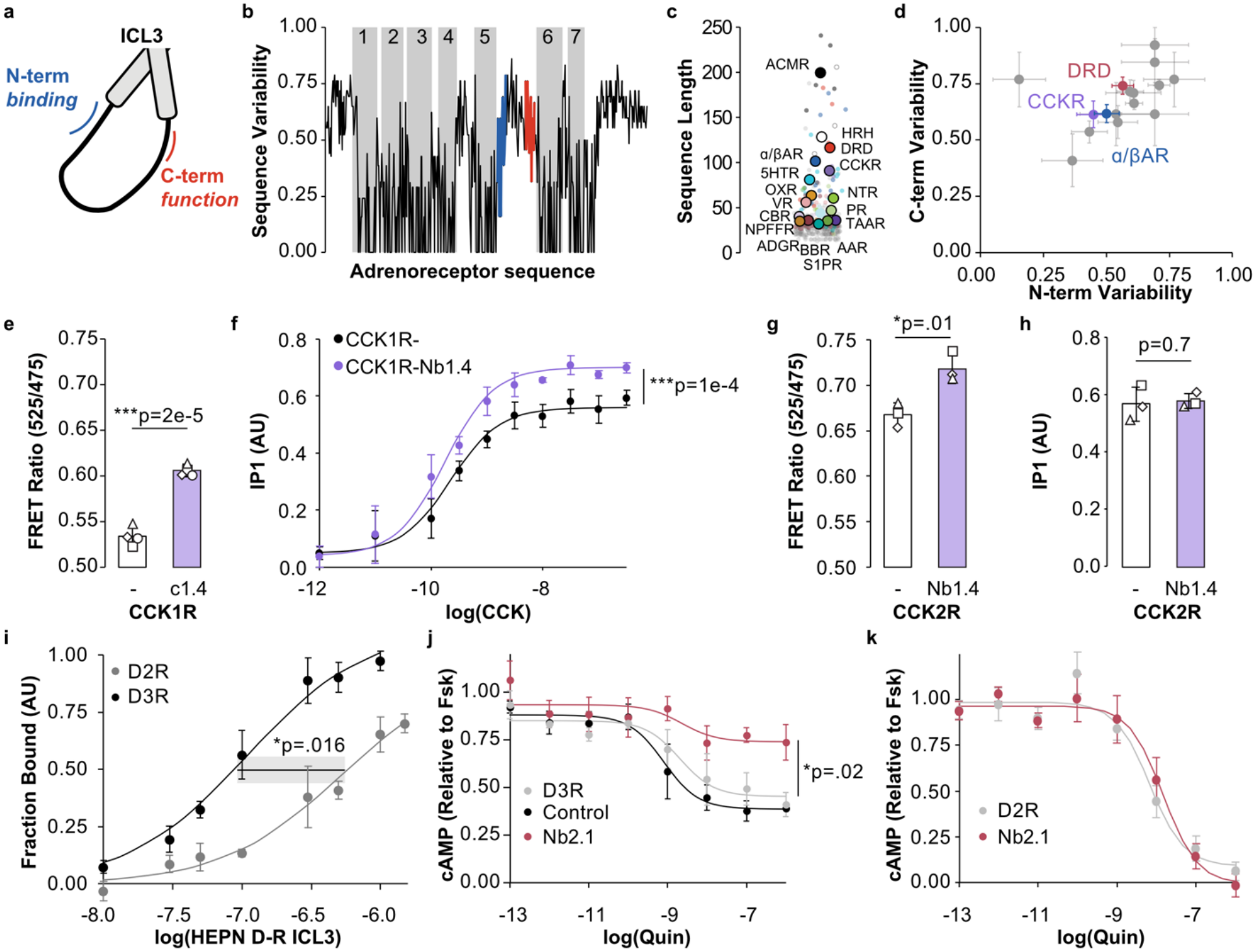
ICL3 is a receptor subtype specific allosteric site. **a.** Model of <u>N-term</u>inal and <u>C-term</u>inal regions that are leveraged by Vhh modulators of β2AR (VhhH7) and β3AR (Nb0.2). **b.** Sequence variability across the 9 human adrenoreceptor sequences. Sequence variability computed as similarity-weighted Shannon entropy at each position, relative to the maximum potential Shannon entropy of the adrenoreceptor group. N- and C-term sites in ICL3 are highlighted, and TMs are shaded **c.** ICL3 sequence lengths of GPCRs (residues TM5.56-TM6.37). GPCR sub-families with sufficient ICL3 lengths for unique ICL3 N-term and ICL3 C-term sequences are highlighted. The average ICL3 length of each sub-family is shown in larger points. **d.** Sequence variability of the N- and C-term sites across GPCR sub-families. Cholecystokinin (CCK), adrenoreceptor (α/βAR), and dopamine receptor (DRD) subfamilies indicated. Points are the mean ± standard error of mean (N=13 sequence positions). **e.** Live cell basal FRET Ratio of CCK1R control (-) versus CCK1R-Nb1.4 fusion. Bars indicate mean ± standard deviation (N=4 independent experiments). Statistical comparison shown from student’s t-test, where *** indicates p<0.0001 (t=-12.0, 6 degrees of freedom). **f.** Cholecystokinin 26-33 (CCK) dose-inositol phosphate (IP1) response of CCK1R versus CCK1R-Nb1.4 fusion. Points indicate mean ± standard error of mean, and line is the fit of the mean points (N=4 independent experiments). Statistical comparison of maximal values shown from student’s t-test, where *** indicates p<0.0001 (t=-8.8, 6 degrees of freedom). Expression level data in Supporting Figure 6d.**g.** Live cell basal FRET Ratio and (**h**) IP1 response to saturating (1 µM) CCK downstream of CCK2R control (-) and CCK2R-Nb1.4 fusion. Bars indicate mean ± standard deviation (N=3 independent experiments). Statistical comparison shown from student’s t-test, where * indicates p<0.05 (f: t=-4.2, 4 degrees of freedom, g: t=0.3, 4 degrees of freedom). Expression level data in Supporting Figure 6h. **i.** Binding of HEPN D2R ICL3 (K_D_=660±140nM) and HEPN D3R (K_D_=90±15nM) ICL3 to Nb2.1 displayed on the surface of yeast. Points indicate mean ± standard error of mean of 3 independent experiments, and curves indicate the fit of the mean data. Statistical comparison of Kd values shown is from a student’s t-test (t=4.0, 4 degrees of freedom). **j.** Inhibition of 3 µM fsk-stimulated cAMP downstream of D3R treated with quinpirole (quin). D3R was co-transfected with TagRFP-CAAX tagged Control Vhh or Nb2.1. Points indicate mean ± standard error of mean, and curves are the fit of the mean values (N=4 independent experiments). Statistical comparison of maximum inhibition shown is from one-way ANOVA (F=8.9, 9 degrees of freedom). Nb0.2 expression data in Supporting Figure 6j.**k.** Inhibition of 3 µM fsk-stimulated cAMP downstream of D2R treated with quin. D2R was co-transfected with TagRFP-CAAX tagged Nb2.1. Points indicate mean ± standard error of mean, and curves are the fit of the mean values (N=5 independent experiments). Nb0.2 expression data in Supporting Figure 6j.

**Supporting Figure 6.**
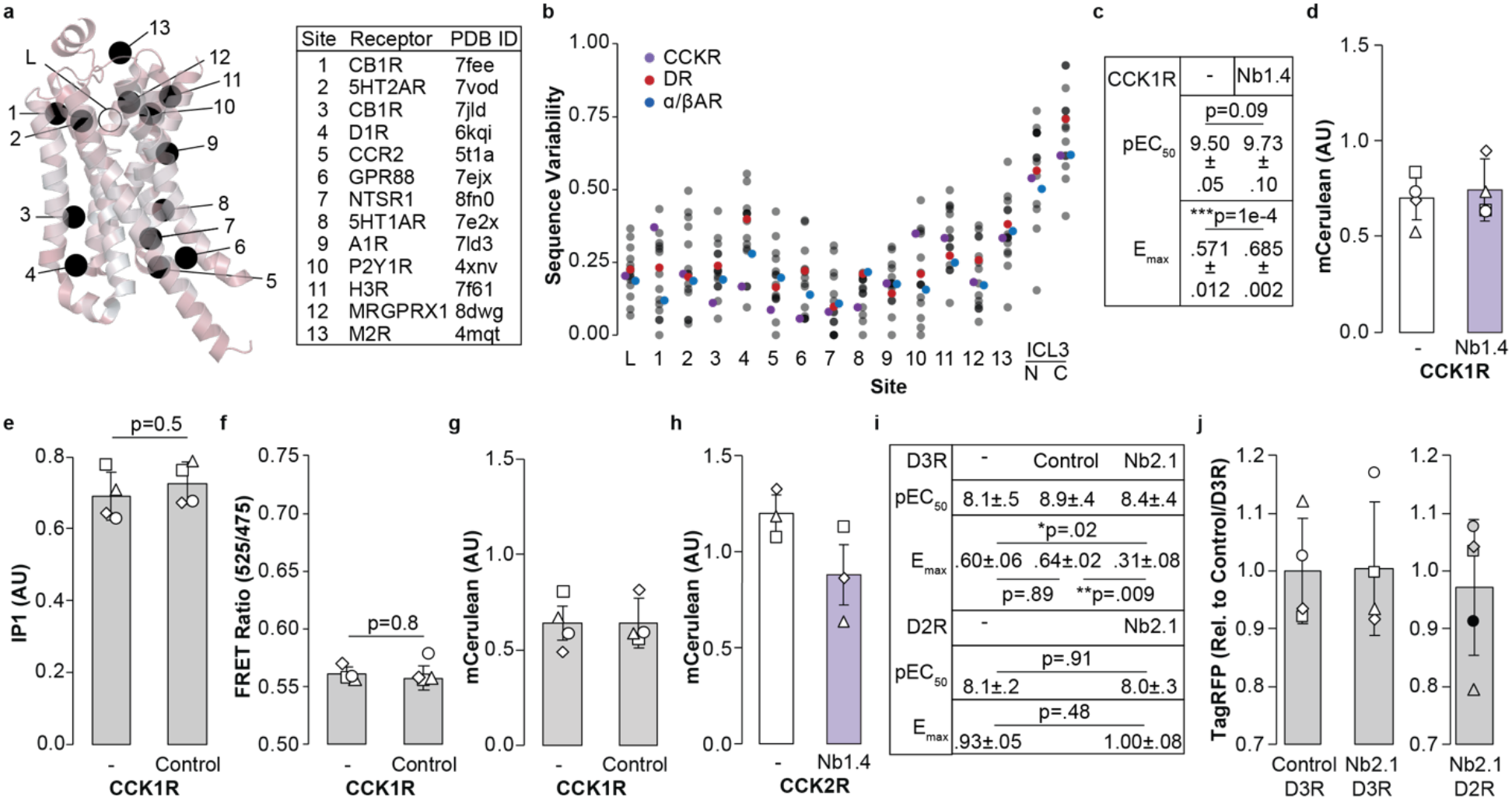
Supporting data for Figure 6. **a.** Ligand binding site (L) and structurally resolved allosteric binding pockets (1-13) mapped onto the β2AR structure (pdb id: 3sn6)^21^. Receptor shaded by sequence variability (Figure 6b). **b.** Mean sequence variability of ligand and allosteric ligand binding sites. Each point represents a different receptor subfamily. **c.** Table of pEC_50_ and E_max_ values from CCK1-IP1 signaling assay (Figure 6e). Statistical comparisons shown from student’s t-test, where *** indicates p<0.0001 (pEC_50_: t=2.0, 6 degrees of freedom, E_max_: t=-8.8, 6 degrees of freedom). **d.** mCerulean fluorescence values for experiments shown in Figures 6d-e. **e.** FRET Ratio and (**f**) IP1 response to saturating (1 µM) CCK downstream of CCK1R control (-) and CCK1R-Control Vhh fusion. Bars indicate mean ± standard deviation (N=4 independent experiments). Statistical comparisons shown from student’s t-test (e: t=0.8, 6 degrees of freedom, f: t=0.3, 6 degrees of freedom). **g.** mCerulean fluorescence values for experiments shown in Supporting Figures 6e-f. **h.** mCerulean fluorescence values for experiments shown in Figures 6g-h. Table of pEC_50_ and E_max_ values from D3R (Figure 6i) and D2R (Figure 6j) cAMP signaling assays. Statistical comparisons shown for D3R values from one-way ANOVA followed by Tukey’s post-hoc test, where * indicates p<0.05 and ** indicates p<0.01 (pEC_50_: F=0.9, 9 degrees of freedom, E_max_: F=8.9, 9 degrees of freedom). Statistical comparisons shown for D2R values from student’s t-test (pEC_50_: t=0.1, 8 degrees of freedom, E_max_: t=-0.7, 8 degrees of freedom). **j.** TagRFP expression levels of Nb constructs from D3R (Figure 6j, left) and D2R (Figure 6k, right) cAMP signaling assays.

We sought to target additional GPCR ICL3s with Vhh modulators through the same principles as β-ARs. Following a similar procedure as β3AR Vhh discovery (Figure 4), we discovered Vhh modulators of two different GPCRs for which subtype selectivity is advantageous from a drug discovery perspective: a positive modulator for the cholecystokinin 1 receptor (CCK1R)^45^ and a negative modulator for the dopamine 3 receptor (D3R)^46^. Our top candidate from HEPN CCK1R ICL3 selection and CCK1R functional screening, Nb1.4, enhances maximal IP1 accumulation downstream of G_q_ activation in the context of a receptor-Vhh fusion construct (Figure 6e-f, Supporting Figure 6c-d). In the same context of CCK1R fusion, a non-interacting control Vhh fails to modulate IP1 accumulation at a saturating agonist concentration (Supporting Figure 6e-g). Although Nb1.4 interacts with CCK2R in the context of a fusion construct (Figure 6g), it has no effect on IP1 accumulation downstream of CCK2R treated with a saturating concentration of agonist (Figure 6h, Supporting Figure 6h).

In contrast to other Vhh characterized in this study, our top candidate from HEPN D3R ICL3 selection, Nb2.1, appeared to be selective for HEPN D3R ICL3 binding (Kd=90 nM) by ∼1 log order of magnitude relative to HEPN D2R ICL3 binding (Kd=660 nM) (Figure 6i). Nb2.1-CAAX co-transfection decreases the maximal inhibition of forskolin-stimulated cAMP downstream of D3R, as well as D3R co-transfected with a CAAX tagged control Vhh (Figure 6j, Supporting Figure 6i-j). Nb2.1 co-transfection with D2R does not measurably change the D2R signaling profile (Figure 6k, Supporting Figure 6i-j), indicating that Nb2.1 is a selective modulator of D3R under these experimental conditions. The β-AR, CCK1R, and D3R ICL3 modulatory Vhh, described in this study, demonstrate the broad applicability of ICL3 modulation across pharmacological responses (positive and negative modulation) as well as GPCR-mediated signaling pathways (G_s_, G_i_ and G_q_ coupled receptors).

## Discussion

In this study, we demonstrate that allosteric modulators that target disordered loop regions achieve both target selectivity and tuning of receptor signaling specificity. Target selectivity is a more broadly reported advantage of allosteric modulators, wherein they interact with regions of their target protein that are evolutionarily nonconserved^47^, or preferentially stabilize aspects of the target protein’s structural ensemble that are distinguishable between homologous proteins^48^. ICL3 serves as a sequence unique IDR target site (Figure 6d) that distinguishes related receptor subtypes more than other structurally resolved allosteric sites (Supporting Figure 6b). Vhh can selectively modulate receptor signaling through specifically binding their target ICL3, exemplified in modulation of the D3 receptor with Nb2.1 (Figure 6i-k). In the absence of specificity for binding, in the case of both β2AR (Figure 3) and β3AR (Figure 4) ICL3 targeted Vhh, selectivity of signaling modulation still exists through subtype specific conformational changes that are triggered by Vhh interaction with its target ICL3 (Figure 5a-c). We propose that these Vhh selectively release autoregulatory constraints that otherwise block the intracellular G protein binding site, with the key residues involved being sequence divergent between β-AR subtypes (Figure 4g).

Targeting ICL3 with allosteric modulators provides the opportunity of unique pharmacological outcomes that would be otherwise difficult to achieve targeting a structured region of the receptor. Typically, GPCR allosteric modulators work through well-defined structural mechanisms, either preferentially stabilizing inactive (NAM)^49^ or active (PAM) states of the receptor^50,51^, or influencing interaction of receptor and intracellular effectors, either through blocking interactions (NAM)^52^ or stabilizing them (PAM)^53^. In contrast, ICL3 targeted modulators shift the IDR conformational ensemble to influence the strength of signaling effector coupling to the receptor. The plasticity inherent to modulation through a disordered region leads to differential signaling outcomes based on receptor target. In one case, β2AR ICL3 targeted Vhh selectively amplify G_s_ signaling^12^ (Figure 3, Figure 5f). On the other hand, Nb0.2, a β3AR ICL3 targeted Vhh, amplifies signaling through multiple subtypes of G protein (Figure 4b, Figure 5f). This promiscuous signal amplification, mediated by Nb0.2, yields a sufficient signaling response to trigger β-AR mediated lipolysis and metabolic activation of human adipocytes (Figure 5).

We find that modulatory Vhh targeting β2AR and β3AR ICL3 leverage multiple conformational hubs that differentially regulate receptor signaling (Figure 2f, Figure 4k). The convergence in function between β2AR and β3AR ICL3 that we observe, despite divergence in sequence, is consistent with established properties of IDRs: sequence composition, wherein the presence of conserved amino acid sequence motifs determines protein function^54^, and chemical composition, wherein the presence of certain amino acid chemistries dictates function irrespective of their sequence order^55,56^. Sequence and chemical context have mutual roles in different IDR contexts, wherein the presence of either can render an IDR functional^57^. In the case of modulation through ICL3, we interpret that sequence composition dictates Vhh binding to the ICL3 (Figure 4h-i), while chemical composition dictates the autoregulatory constraints that enable or restrict G protein coupling (Figure 4j). We postulate that the interplay between sequence and chemical contexts, which is unique to individual ICL3s (Figure 6d), drives the observed selective modulation of ICL3 conformation (Figure 5a-c).

Conformational stabilization is a widely successful strategy to yield structural insights into the functions of dynamic proteins like GPCRs^58,59^. In this study, we describe a strategy (HEPN ICL3) that puts a folding constraint on a disordered loop, rendering it with sufficient stability to characterize Vhh that bind the loop domain (Figure 1). We used HEPN ICL3 to perform affinity maturation of a β2AR targeted Vhh, facilitated by extending the binding interface of the CDR2 region to create additional contact points (Figure 3a). The matured clone, VhhH7, acts as a positive allosteric modulator that stabilizes the ICL3 conformation to release autoregulatory constraints and enhance receptor-G protein coupling (Figure 3). We use HEPN ICL3 to identify novel Vhh that bind to the ICL3s of β3AR (Nb0.2, Figure 4), CCK1R (Nb1.4, Figure 6), and D3R (Nb2.1, Figure 6). Nb0.2 and Nb1.4 binders serve as positive allosteric modulators, demonstrating that the mechanism of β2AR modulatory Vhh extends to other GPCRs with divergent ICL3 sequences. Our D3R modulator, Nb2.1, suggests that stabilization of autoregulatory conformations of ICL3, rather than releasing them, is a potential mechanism for negative modulation of GPCR signaling (Figure 6 i-k). This finding is corroborated by a NAM Vhh that binds the ICL3 of the luteinizing hormone receptor^60^. An alternate mechanism for NAM activity of Nb2.1, however, is the steric occlusion of the G protein binding site by the Vhh itself.

We hypothesize that maintenance of the adjoining secondary structure elements at the disorder-order interface in the HEPN ICL3 scaffold captures conformational dynamics of the ICL3 region that are relevant for receptor signaling. We demonstrate that for the structural prototype β2AR, the conformation of the ICL3 region can propagate onto the receptor itself, such that conformations of the loop that allow for G protein binding are consistent with signaling competent states of the adjoining transmembrane helices^4^. For other GPCRs, such as α_2A_AR, the presence of the ICL3 impairs these same conformational dynamics^3^. Regardless, the context of the adjoining transmembrane helices is critical for the interpretation and understanding of ICL3 function. The ICL3-adjacent helical elements both provide end-end distance constraints and act as a conformational hub to emulate states that are relevant for ICL3 autoregulation. We posit that the context of local structured elements adjacent to IDRs, as achieved through the HEPN ICL3 scaffold, is critical to both interrogate the function of IDRs as well as leverage IDRs in drug discovery.

## Materials and Methods

### Bacterial Expression and Purification

HEPN ICL3 constructs used throughout the manuscript (HEPN-β1-3AR ICL3, HEPN D1-3R ICL3, HEPN CCK1-2R ICL3) were synthesized by overlap-extension PCR and inserted into the pET15b vector (Novagen cat#69661-3) with an N-terminal SNAP tag and a C-terminal 6xHis tag following standard cloning procedures.

Shuffle T7 Express LysY *Escherichia coli* (New England Biolabs cat#C3030J) were transformed with a pET15b expression plasmid containing the protein of interest. 15 mL cultures were grown overnight (37°C, 225rpm shaking) in 100 µg/mL carbenicillin (Sigma-Aldrich cat#C1389-5g) selective Luria-Bertani broth (Fischer Scientific cat#DF0446-07-5) to saturation. Cultures were diluted in 0.4 L carbenicillin (100 µg/mL) selective Terrific Broth (VWR cat#9003-322) at an initial OD600=0.05 and grown (37°C, 225rpm shaking) to an OD600≥0.6 and ≤1.0. Cultures were subsequently induced with 0.6 mM sterile Isopropyl β-D-1-thiogalactopyranoside (IPTG, Fischer Scientific, cat#BP175510) and grown for 5 hours (25°C, 225 rpm shaking). HEPN constructs were induced with 0.3 mM sterile IPTG and grown for overnight (15°C, 225 rpm shaking).

Expression cultures were centrifuged (Beckman-Coulter, 15 min @ 5000rpm, 4°C), media was decanted and pellets resuspended in 50 mL Phosphate-Buffered Saline (PBS, Life Technologies cat#10010023). Resuspended pellets were centrifuged (15 min @ 3220 xG, 4°C), buffer was decanted and pellets were flash frozen in liquid N_2_.

Pellets were resuspended to homogeneity in 15 mL lysis buffer containing 20 mM HEPES pH 7.4, 150 mM NaCl, 10 mM imidazole, 10 mM MgCl_2_, 5 mM CaCl_2_, 1% (w/v) Triton-X-100 (Fischer Scientific cat#BP151500), 10 µg/mL Dnase I (Roche cat#10104159001), 10 µg/mL Aprotinin (Cayman Chemical cat#14716), 10 µg/mL Leupeptin (Cayman Chemical cat#14026), and 1 µg/mL Phenylmethyl Sulfonyl Fluoride (PMSF, Sigma-Aldrich cat#52332). After a 20 min incubation at 4°C on a rotating platform, lysate was sonicated (40 kHz, 10s on, 10s off) for 15 minutes total. Lysate was then clarified by centrifugation (20 minutes at 18000xG, 4°C). 1 mL Ni-NTA slurry (Qiagen cat#30210) was equilibrated with wash buffer by first spinning the slurry at 1000xG for 1 minute, removing supernatant by vacuum, and resuspending in 1 mL wash buffer (20 mM HEPES pH 7.4, 150 mM NaCl, and 10 mM imidazole). This procedure was repeated once. The resin was then resuspended with clarified lysate and incubated for 60 min at 4°C on a rotating platform. Resin was centrifuged (1000xG, 2 minutes, 4°C), flow-through was removed by centrifugation, resin was resuspended in 3 mL wash buffer, and resuspension was pipetted onto a 5 mL column (Qiagen cat#34924). Columns were washed with 5 mL wash buffer, 5 mL wash buffer with 500 mM NaCl, 5 mL wash buffer, 1.5 mL wash buffer with 25 mM imidazole, 1.5 mL wash buffer with 50 mM imidazole, and 0.5 mL wash buffer with 100 mM imidazole. Protein was eluted in 1 mL fractions using a buffer composed of 20 mM HEPES pH 7.4, 150 mM NaCl, and 250 mM imidazole. 1 mL fractions were size separated on a Superdex 75 Increase10/200 GL column (Cytiva cat#29148721) in a 20 mM HEPES pH 7.4, 150 mM NaCl running buffer. Peak fractions were collected and analyzed for purity by SDS-PAGE. Fractions containing protein of interest were, concentrated using 10 (for proteins with molecular weight ≤ 40 kDA) or 30 kDA molecular weight cutoff centrifugal filters (Amicon® Ultra-4, cat#UFC8010/8030). Protein concentration was determined by 280nm absorbance (Thermo Scientific Nanodrop One). 12.5% w/v sucrose was added to protein concentrates, and aliquots were flash frozen and stored at -80°C.

For labeling of SNAP-tagged proteins, 62.5 µL of 12.5 µM protein in running buffer supplemented with 20 µM BG-conjugates (BG-Biotin, New England Biolabs cat#S9110S; SNAP-Surface 488 (BG-AF488), New England Biolabs cat#S9124S; SNAP-Surface Alexa Fluor 546 (BG-AF546), New England Biolabs cat#S9132S; SNAP-Surface Alexa Fluor 647 (BG-AF647), New England Biolabs cat#S9136S) were incubated overnight at 4°C. Excess fluorophore was removed by desalting the sample into running buffer using 7 kDa cutoff Zeba-spin columns (Thermofisher cat#PI89883) following the manufacturer’s specifications.

### Antibody fragment-eGFP binding assay (Figure 1b-c, Supporting Figure 4k)

ScFv5 with an N-terminal eGFP tag, and single domain antibodies (VhhL5v4A, Nb0.2, Methods Table 1) with C-terminal eGFP were synthesized as synthetic gene fragments (IDT) and cloned into a pET15b vector with a C-terminal 6xHis tag. β2AR ICL3 sequence (Residues 5.56-6.37) with an N-terminal SNAP tag (“ICL3 only”, Figure 1b) was synthesized by PCR and cloned into a pET15b vector with a C-terminal 6xHis tag. Antibody fragments were prepared as outlined in the *Bacterial Expression and Purification* section.

**Methods Table 1.** Sequences of antibody fragments used in this study. CDRs are indicated in bold.

| **Target** | **Antibody Fragment** | **Sequence** |
|---|---|---|
| β2AR | ScFv5 | EVQLQQSGAELARPGASVKLSCKASG**YIFTDYYIN**WVRQRTGQGFEWIGEI**YPGSGNID**YNERFKDKATLTADKSSSTAYMQLSSLTSEDSAVYFC**VRGFG**YWGQGTTLTVSSGGGGSGGGGSGGGGSGGGGSGGGGSDIKMTQSPSSMYASLGERVTITCKAS**QDINSYLS**WFQQKPGKSPKTLI**YRANR**LVDGVPSRFIGTGSGQDYSLTISSLDYADMGIYYC**LQYDEFPYT**FGGGTKLEIK |
| β2AR | VhhL5v4A | QVQLQESGGGLVQAGGSLRLSCAAS**GSISAYLSM**GWYRQAPGKQRELVAA**IHSGYRANRGTT**NYADSVKGRFTISRDNAANTVYLQMNSLKPEDTAVYYC**AAYDEFPYTYDY**WGQGTQVTVSS |
| β2AR | VhhL5vH7 | QVQLQESGGGLVQAGGSLRLSCAAS**GSIRRYLSM**GWYRQAPGKQRELVAA**IHSGYFGGCGTT**NYADSVKGRFTISRDNAANTVYLQMNSLKPEDTAVYYC**AAYDEFDYTYDY**WGQGTQVTVSS |
| β3AR | Nb0.1 | QVQLQESGGGLVQAGGSLRLSCAAS**GTIFGYDYM**GWYRQAPGKERELVAS**IDNGAST**YYADSVKGRFTISRDNAKNTVYLQMNSLKPEDTAVYYC**AAAFRDDVRELNLHTY**WGQGTQVTVSS |
| β3AR | Nb0.2 | QVQLQESGGGLVQAGGSLRLSCAAS**GNIFWNVLM**GWYRQAPGKERELVAA**ITYGAIT**NYADSVKGRFTISRDNAKNTVYLQMNSLKPEDTAVYYC**AASSEEVYEYVY**WGQGTQVTVSS |
| β3AR | Nb0.3 | QVQLQESGLVQAGGSLRLSCAAS**GTIFHTYYM**GWYRQAPGKEREFVAA**INTGSST**NYADSVKGRFTISRDNAKNTVYLQMNSLKPEDTAVYYC**AVPIPGQGAESVVQY**WGQGTQVTVSS |
| β3AR | Nb0.4 | QVQLQESGGGLVQAGGSLRLSCAAS**GTIFGDLDM**GWYRQAPGKEREFVAA**ISHGGTT**NYADSVKGRFTISRDNAKNTVYLQMNSLKPEDTAVYYC**AVAQYPQYDAGEPYYY**WGQGTQVTVSS |
| β3AR | Nb0.5 | QVQLQESGGGLVQAGGSLRLSCAAS**GYISPILDM**GWYRQAPGKERELVAA**INEGAIT**NYADSVKGRFTISRDNAKNTVYLQMNSLKPEDTAVYYC**AAGDDYPSTFRTLFLY**WGQGTQVTVSS |
| β3AR | Nb0.6 | QVQLQESGGGLVQAGGSLRLSCAAS**GYIFGFVYM**GWYRQAPGKERELVAS**IDNGAST**YYADSVKGRFTISRDNAKNTVYLQMNSLKPEDTAVYYC**AAAFRDDVRELNLHTY**WGQGTQVTVSS |
| CCK1R | Nb1.4 | QVQLQESGGGLVQAGGSLRLSCAAS**GSISLYPDM**GWYRQAPGKERELVAG**ISLGGST**NYADSVKGRFTISRDNAKNTVYLQMNSLKPEDTAVYYC**AAVYYLPPRYSY**WGQGTQVTVSS |
| CCK1R | Control | QVQLQESGGGLVQAGGSLRLSCAAS**GTIFSRTEM**GWYRQAPGKEREFVAA**INIGSNT**NYADSVKGRFTISRDNAKNTVYLQMNSLKPEDTAVYYC**AVRPYQSANTVTQRWPNYLY**WGQGTQVTVSS |
| D3R | Nb2.1 | QVQLQESGGGLVQAGGSLRLSCAAS**GTISDEYNM**GWYRQAPGKERELVAG**IGYGTTT**NYADSVKGRFTISRDNAKNTVYLQMNSLKPEDTAVYYC**AAPQPGYPNVDDSHRY**WGQGTQVTVSS |
| D3R | Control | QVQLQESGGGLVQAGGSLRLSCAAS**GTISQAPGM**GWYRQAPGKERELVAA**IGYGANT**YYADSVKGRFTISRDNAKNTVYLQMNSLKPEDTAVYYC**AVTWDDESYSYGYRNGIHAY**WGQGTQVTVSS |

100 µL of 100 µg/µL neutravidin (Thermofisher, cat#A2666) in 0.1 M bicarbonate pH 9.6 solution was added to each well of a 96 well plate (Greiner Bio-One, cat#655097) and incubated overnight at 4°C. The next day, the neutravidin solution was aspirated by vacuum manifold, replaced with 100 µL running buffer + 1% w/v bovine serum albumin (BSA, Sigma-Aldrich cat#A7906), and incubated for 1 hour at room temperature on a shaking platform. The blocking solution was aspirated by vacuum manifold, and the plate was left to dry overnight at 4°C.

100 µL of 1.5 µM biotinylated HEPN-β1-3AR ICL3 sample or a biotin-only control in assay buffer (running buffer + 1 mg/mL BSA) was added to each well and incubated for 20 minutes at room temperature. Wells were then washed twice by aspirating the solution via vacuum manifold and adding 100 µL cold assay buffer. 100 µL of eGFP-tagged single-chain variable fragment was added to each well and incubated 90 minutes at room temperature. Wells were then washed 6 times following the above procedure, leaving 100 µL assay buffer in each well. eGFP fluorescence was then measured, using 100 µL assay buffer on its own as a reference well (Tecan infinite 200 pro, bottom read, excitation 485nm, emission 535, gain 200 (Figure 1b)/gain 175 (Figure 1c)/gain 150 (Supporting Figure 4k)). Each sample was performed in technical duplicate wells.

Concentration response values (Sample-control well) were fit to a saturation binding equation:

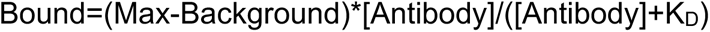

Binding values in Figure 1c are plotted as (Sample-control), while values in Supporting Figure 3k are plotted relative to the fit (Max-Background) value of each biological replicate of each condition.

### HEPN ICL3 FRET assay

Vhh used throughout the manuscript (VhhL5v4A, VhhH7, and Nb0.2) were amplified by PCR and inserted into the pET15b vector with a C-terminal 6xHis tag following standard cloning procedures. Vhh were prepared as outlined in the *Bacterial Expression and Purification* section.

Mutations (TAG nonsense mutants and alanine scanning) to HEPN β-AR ICL3 were performed using a modified site-directed mutagenesis protocol^49^. The tRNA/Synthetase plasmid used to introduce p-Azido-L-phenylalanine into HEPN β-AR ICL3 nonsense mutants (pEVOL-pAzF) was a gift from Peter Schultz (Addgene plasmid # 31186; http://n2t.net/addgene:31186; RRID:Addgene_31186)^61^. The general *Bacterial Expression and Purification* procedure was used with the following modifications: Shuffle T7 Express LysY *Escherichia coli* were co-transformed with pEVOL-pAzF, selective media additionally contained 34 µg/mL chloramphenicol (Sigma-Aldrich cat#C1919-25g), expression cultures were 0.1 L volume, cells were additionally induced with 0.02% w/v L-Arabinose (Sigma-Aldrich cat#A91906-25g) and 1 mM 4-Azido-L-phenylalanine (Vector Laboratories cat#CCT-1406). After affinity chromatography, 250 mM imidazole elution fractions were concentrated to 120 µL (Ultra 0.5 mL 30 kDa cutoff columns, Sigma-Aldrich cat#UFC503024) following manufacturer’s specifications. Concentrates were incubated with 10 µM BG-AF546 and 10 µM AZDye488-DBCO (Vector Laboratories cat#CCT-1278) overnight at 4°C. Excess fluorophore was removed by desalting the sample into running buffer using 7 kDa cutoff Zeba-spin columns (Thermofisher cat#PI89883) following the manufacturer’s specifications.

The resulting HEPN ICL3 FRET sensors were resuspended in running buffer to an equivalent of ∼1.5% of excitation counts/second (0.12 MHz for emission pulses for an 8 MHz excitation pulse) (a final concentration of ∼100 nM). Vhh was added for a final reaction volume of 100 µL. For conditions without Vhh, an equivalent volume of running buffer was added. Reactions were equilibrated for 5 minutes prior to reading. Each reaction was loaded into an optical quartz cuvette. Measurements were taken by time-correlated single photon counting (DeltaPro, Horiba Scientific) using a 479 nm pulse diode laser, a neutral density filter, a 515 nm long-pass emission filter, and a neutral density filter on the detector. Time-resolved fluorescence decay data were fit to the equation:

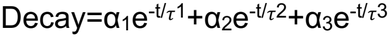

The three exponential fit was optimized empirically (χ^2^∼1.25, where two-exponential fit χ^2^∼1.4). Amplitude-weighted average lifetimes (*τ_avg_*) were calculated from the three exponential decay equation:

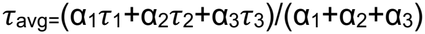

Each condition was performed in technical duplicate or triplicate, depending on sensor yield.

### GPCR ΔFRET assays (Figure 1, Figure 2)

Human ADRB2 and G_s_ peptide/miniG_s_/VhhH7 effector fusions were cloned into the pcDNA5/FRT vector (Thermofisher, cat#V601020) as SPASM sensors, with Gly-Ser-Gly repeats between domains (Receptor-4xGSG-mCitrine-4xGSG-10 nm ER/K linker-4xGSG-mCerulean-4xGSG-effector)^28^.

Mini G_s_ was cloned into the pet15b vector with an N-terminal 6xHis tag following standard cloning procedures. The general *Bacterial Expression and Purification* procedure was used to create this reagent.

Expi293F cells (a kind gift from Dr. Robert J. Lefkowitz) were cultured in Expi293 media (Thermofisher cat#A1435101) at 37°C with 125rpm shaking and 8% CO_2_. Cells were seeded in 15 mL cultures in 125 mL Erlenmeyer flasks 3 days prior to transfection at 2*10^5^ cells/mL. 15 µg plasmid DNA, 80 µL polyethylenamine (Polysciences cat#23966), and 1.4 mL Opti-MEM (Thermofisher cat#31985070) were combined, incubated for 15-30 minutes, and added to cultures. Transfected cells were incubated for ∼24 hours before harvesting.

For vesiculation-based experiments (Figure 2c-e), cells were centrifuged (5 min, 300x g) and the media was aspirated by vacuum manifold. Cell pellet was resuspended in 30 mL PBS and centrifuged again as above. Cells were resuspended again in 30mL vesiculation buffer (10 mM HEPES pH 7.4, 150 mM NaCl, 20 mM CaCl_2_, 2 mM N-ethylmaleimide (Sigma-Aldrich, cat#E3876)) and incubated at 30°C with shaking at 180 rpm for 2 hours. Cellular debris was removed by centrifugation (1,000x g for 1 min) and supernatant was collected. To collect additional vesicles, debris was resuspended in 20 mL PBS, briefly vortexed, and centrifuged again (1,000x g for 1 min). The 50 mL of combined decanted supernatant was centrifuged one additional time (1,000x g for 2 min) to better remove cellular debris. Vesicles were collected from the resulting supernatant by centrifugation (3,200x g for 40 min at 4°C). The supernatant was removed by vacuum manifold, and pelleted vesicles were resuspended in 5 mL low salt FRET assay buffer (20 mM HEPES pH 7.4, 25 mM KCl, 5 mM MgCl_2_). The centrifugation step was repeated, and vesicles were resuspended in 0.5 mL low salt FRET assay buffer. Analytical fluorescence spectra (Fluoromax 4, Horiba Scientific) were used to confirm expression level (mCerulean peak emission (excitation 430 nm/475 nm):optical density emission (excitation 430 nm/emission 450 nm) ratio of 1.0 ± 0.2) and sensor integrity (mCitrine peak emission (excitation 490 nm/emission 525 nm):mCerulean peak emission (excitation 430 nm/emission 475 nm) ratio of 2.0 ± 0.2)). Vesicles were stored on ice at 4°C for up to 2 weeks.

For crude membrane-based experiments (Figure 3f-h), cells were centrifuged (5 min, 300x g) and the media was aspirated by vacuum manifold. Cell pellet was resuspended in 30 mL PBS and centrifuged again as above. Cells were resuspended in 1.2 mL hypotonic lysis buffer (10 mM HEPES pH 7.4, 1 mM EGTA, 1.5 µg/mL aprotinin, 1.5 µg/mL leupeptin, 5 µg/mL PMSF) and incubated for 30 minutes. Lysates were then homogenized by passing through a 1 mL syringe with a 20-gauge needle 40 times. Nuclei and intact cells were separated from the lysate by centrifugation (1000x g, 2 min, 4°C). Lysates were centrifuged (135,000 x g, 25 min, 4°C). Spun-down lysate was resuspended in FRET assay buffer (20 mM HEPES, 150 mM NaCl, 10 mM KCl, 5 mM MgCl_2_; 1 mL/15 mL culture). Pellets were homogenized by passing through a 1 mL micropipette ten times. Lysate was centrifuged again following the same procedure and resuspended in 0.5 mL FRET assay buffer supplemented with 12% sucrose. Pellets were then homogenized again, first by passing through a 1 mL micropipette ten times, then passing through a 26-gauge needle 20 times. Analytical fluorescence spectra (Fluoromax 4, Horiba Scientific) were used to confirm expression level (mCerulean peak emission (excitation 430 nm/475 nm):optical density emission (excitation 430 nm/emission 450 nm) ratio of 1.0 ± 0.2) and sensor integrity (mCitrine peak emission (excitation 490 nm/emission 525 nm):mCerulean peak emission (excitation 430 nm/emission 475 nm) ratio of 2.0 ± 0.2)). Resuspended lysates were aliquoted, flash frozen in liquid nitrogen, and stored at -80°C. β2AR-SPASM sensor samples were resuspended in FRET assay buffer based on mCerulean fluorescence (1*10^6^ mCerulean counts at 475 nm). A final concentration of 1 µM VhhH7 or 20 µM miniG_s_, and/or isoproterenol (+)-bitartrate salt (Sigma-Aldrich cat#I2760) was added to the membrane or vesicle mixture (100 µL final volume). Reactions were equilibrated for 5 minutes at 25°C with shaking (500 rpm). Each sample was loaded into an optical quartz cuvette. Fluorescence spectra (Horiba Fluoromax 4) for mCerulean were acquired for each sample (excitation 430 nm, emission scan 450 nm-600 nm, bandpass 4 nm). FRET ratio was calculated as the mCitrine (emission 525 nm): mCerulean (emission 475 nm) ratio. Each condition was performed in duplicate. For each experiment, the ΔFRET metric was calculated by subtracting the average FRET ratio of the buffer only conditions from the average FRET ratio of the isoproterenol-treated conditions.

Dose response curves were fit to the equation:

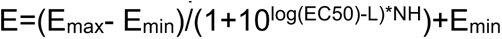

Where E is the response, L is the concentration of isoproterenol, E_max_ is the response at saturating concentrations of isoproterenol, E_min_ is the response in the absence of isoproterenol, EC_50_ is the isoproterenol concentration that gives 50% of the E_max_, and N_H_ is the Hill coefficient of the curve. Curve fitting was performed for each independent experiment, and fit parameters (E_max_, EC_50_) were compared statistically across independent experiments.

### β2AR ICL3 conformational sensor (Figure 3i-j)

pcDNA-β_2_AR L258-TAG (Δ350-413) was used from a previous study^4^. pNEU-hMbPylRS-4xU6M15 was a gift from Irene Coin (Addgene plasmid # 105830; http://n2t.net/addgene:105830; RRID:Addgene_105830)^62^. Expi293T cells were cultured following the same procedure outlined in the *GPCR ΔFRET assays* section.

TCO-K (SiChem cat#SC-8008) was resuspended at 100 mM in 0.2 M NaOH, 15% w/v dimethyl sulfoxide (DMSO), and subsequently diluted to 25 mM in 1 M HEPES pH 7.5^63^. 300 µL of the dilution was added to a 15 mL Expi-293T cultures and incubated in culture conditions for 1-2 hours. Cultures were transfected with 10 µg pNEU-hMbPylRS-4xU6M15 and 5 µg pcDNA-β_2_AR L258-TAG (Δ350-413) following the procedure in *GPCR ΔFRET assays* section and incubated for 48 hours. Crude membrane extracts were prepared following the procedure in the *GPCR ΔFRET Assays* section, with 1% w/v BSA added to the hypotonic lysis buffer.

After the first 135,000xG spin, lysates were resuspended in a labeling buffer composed of 20 mM HEPES pH 7.4, 250 mM NaCl, 10 mM KCl, 5 mL MgCl_2_, 1 mg/mL BSA by passing through a 1 mL syringe with a 20-gauge needle 40 times. 5 µM AzDye488-Azide (Vector Laboratories cat#CCT-1275) / 5 µM AzDye546-Azide (Vector Laboratories cat#CCT-1283). Was added to the lysate and incubated for 30 minutes at 25°C. Aggregates were removed from the labeling reaction by centrifugation (1000x g, 2 min, 4°C). Lysates were centrifuged again (135,000 x g, 25 min, 4°C). Spun-down lysate was resuspended in 0.5 mL FRET assay buffer, homogenized by passing through a 1 mL micropipette ten times, and centrifuged again following the same procedure. Labeled lysates were resuspended in 0.3 mL FRET assay buffer supplemented with 12% sucrose and homogenized again, first by passing through a 1 mL micropipette ten times, then passing through a 26-gauge needle 20 times. Aliquots were snap frozen in liquid nitrogen.

FRET assay was performed following the same procedure outlined in the *HEPN ICL3 FRET Assay* section, but with the neutral density filter removed from the TCSPC instrument to account for lower protein yield (4 nM final AzDye488-Azide labeled sample).

### Yeast Vhh selection and flow cytometry analysis

The VhhL5v4A library was synthesized by overlap extension PCR. This library, along with other Vhh constructs (VhhL5v4A, VhhL5vH7, Nb2.1), were inserted into the pYD1 vector (obtained through Kerafast cat#EF0014-FP, gift from Dr. Andrew C. Kruse)^30^ with an N-terminal mating factor α leader sequence, and a C-terminal SNAP tag followed by a 465 amino acid linker and a glycosylphosphatidylinositol anchor. 10 µL competent *Saccharomyces cerevisiae* strain BJ5645 (ATCC cat#208289) were transformed with 0.2 µg pYDS-Vhh plasmid using the Zymo EZ transformation kit (Zymo Research cat#T2001) following the manufacturer’s specifications. For the VhhL5v4A library transformation, 300 µL competent yeast were transformed with 5.8 µg linearized plasmid and 1.2 µg VHH (with 50bp homology arms overlapping with the pYDS vector sequence) using the EZ yeast transformation II kit (Zymo Research cat#T2001). NbLib (Kerafast cat#EF0014-FP) was a gift from Dr. Andrew C. Kruse.

HEPN ICL3 reagents for analytical staining and selections were prepared as detailed in the *Bacterial expression and purification* section.

Yeast cultures were grown for 24 hours (30°C, 225 rpm shaking) in selective growth media (1.92 g/L amino acid mixture minus Tryptophan (US Biological cat#D9530), 6.7 g/L Yeast Nitrogen Base (Himedia labs cat#M878), 2% w/v glucose, 1:100 Penicillin/Streptomycin (Life Technologies cat#5140122)). For analytical flow cytometry, 1 mL cultures were used for all steps. Saturated cultures were diluted to OD600=0.25 and grown at 30°C with 225 rpm shaking. When cultures reached mid-log phase (OD600∼1-2), media was replaced with selective induction media, replacing the 2% w/v glucose with 1.6% w/v galactose and 0.4% w/v glucose. Induction cultures were grown for 36 hours (25°C, 225 rpm shaking). For selection cultures, volumes scaled based on estimated library size (Methods Table 2). Saturated cultures were diluted to OD600=1 in selective induction media, replacing the 2% w/v glucose with 1.6% w/v galactose and 0.4% w/v glucose. Induction cultures were grown for ∼36 hours (25°C, 225 rpm shaking).

Induced cultures were washed by centrifugation (3220 x g, 2 min, 4°C), removal of media by vacuum manifold, and resuspended in 10 mL selection buffer (20 mM HEPES pH 7.5, 150 mM NaCl, 5 mM maltose, 0.1% w/v BSA). After a second centrifugation stem, yeast were resuspended in 3 mL selection buffer supplemented with negative selection reagent and incubated 20 minutes at 4°C on a rotating platform.

16.67 µg/mL streptavidin beads (Ray Biotech, cat#801-106-5) were added to the yeast solution and incubated another 40 minutes at 4°C on a rotating platform. Solution was flowed through a 30 µm cell strainer (Genessee Scientific cat#25-375), centrifuged (3 min, 3220 xG, 4°C), and resuspended in 25 mL selection buffer. Resuspension was flowed over an LD column (Miltenyi cat#30-042-901) on a MACS separator (Miltenyi cat#130-090-976) pre-equilibrated with selection buffer first adding 7 mL resuspension, flowing over completely, briefly removing the column from the separator to re-orient the beads, then flowing over the remaining solution 1 mL at a time.

LD flow-through was then centrifuged (3 min, 3220 xG, 4°C), resuspended in 3 mL selection buffer containing positive selection reagent, and incubated 60 min at 4°C on a rotating platform. The yeast suspension was then centrifuged (3 min, 3220 xG, 4°C), resuspended in 3 mL selection buffer containing 16.67 µg/mL streptavidin beads, and incubated 20 min at 4°C on a rotating platform. Yeast suspension was then washed by centrifugation (3220 xG, 3 min, 4°C). Supernatant was removed by vacuum manifold and resuspended in 5 mL selection buffer. Solution was flowed through a 30 µm cell strainer, centrifuged (3 min, 3220 xG, 4°C), and resuspended in 25 mL selection buffer. Resuspension was flowed over an LS column (Miltenyi cat#130-042-401) on a MACS separator pre-equilibrated with 5 mL selection buffer. The first 7 mL resuspension was flowed over column to completion before briefly removing the column from the magnet to re-orient the beads. Remaining resuspension was added to the column 1 mL at a time. Column was washed with 5 mL selection buffer, removed from the magnet, and eluted by plunger. Eluate was recovered in 20 mL selective growth media with 2 % w/v glucose for 24 hours (30°C, 225 rpm).

For fluorescence-selections, 2*10^7^ cells were washed once 10 mL selection buffer following the above procedure. Cells were stained in selection reagent (Methods Table 1) and 10 µg/mL Anti-HA 647 antibody (Thermofisher cat#26183-A647) for 1 hour at 4°C on rotating platform, washed once in 5 mL selection buffer, and passed through a 35 µm cell strainer. Cells were washed again and resuspended in 1 mL cold selection buffer. Single 647+, 488+, 546- cells were sorted fusing a BD FACSAria II instrument (UMN Flow Cytometry Resource). Sorted cells were recovered in 3 mL selective growth media with glucose and 1 mg/mL 5-FOA (Zymo Research cat#F-9001) for 48 hours at 30°C.

After recovery, 10^8^ cells were resuspended in 1 mL pH 4.5 freeze-down media (1.9 g/L -Trp media supplement, 6.7 g/L yeast nitrogen base, 10.4 g/L sodium citrate, 2 % w/v glucose, 1:100 Penicillin/Streptomycin (Life Technologies cat#15140122), and 10% w/v DMSO) and stored at -80°C.

**Methods Table 2.**
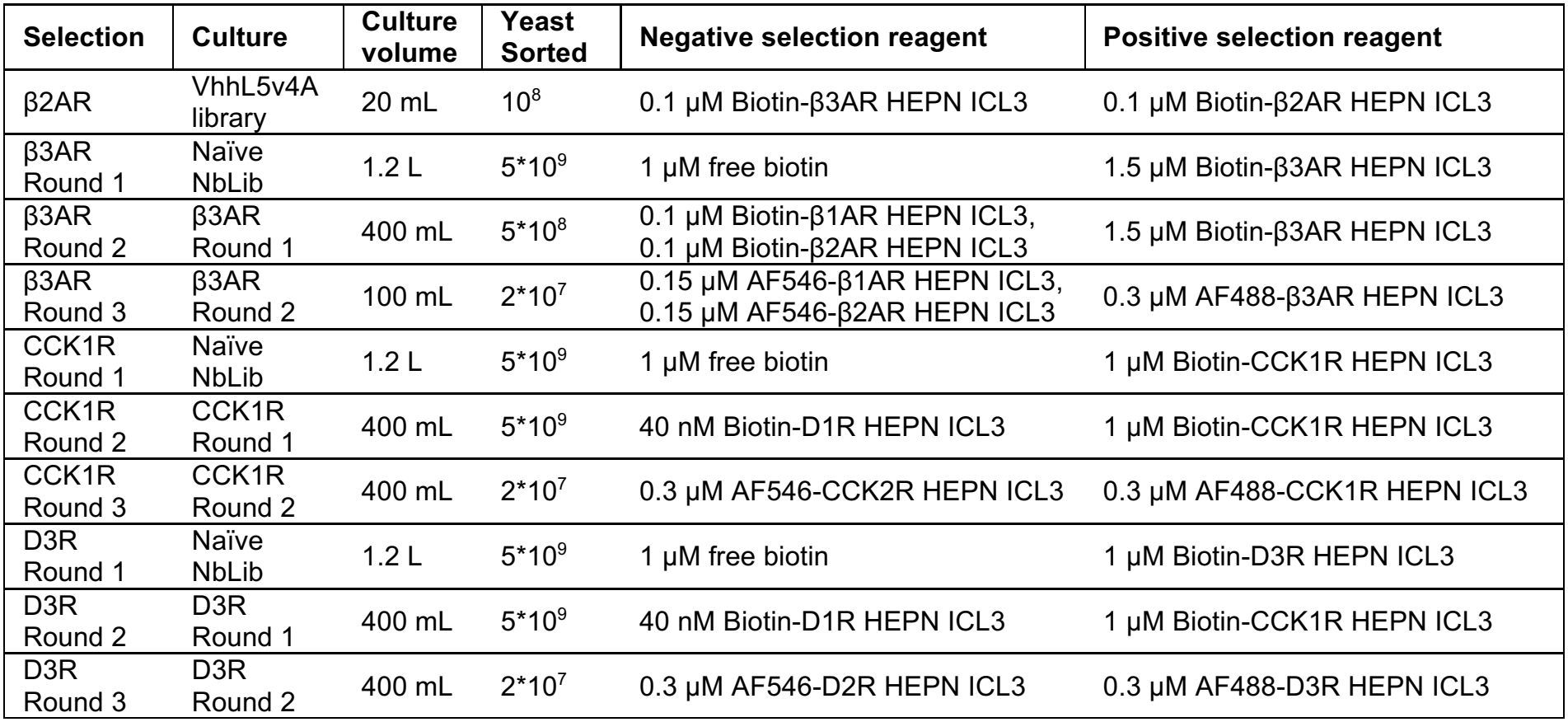
Parameters for yeast selections.

Individual Vhh sequences were recovered by prepping plasmid DNA using the Zymoprep yeast miniprep II kit (Zymo Research cat#D2004) following the manufacturer’s specifications and sanger sequencing recovered plasmid DNA.

For flow cytometry analysis of yeast with SNAP-tagged vector (Figure 3b, Supporting Figure 3a-f, Figure 6i), 2*10^7^ yeast were washed in selection buffer by centrifugation (3220 xG, 2 min, 4°C), removal of supernatant by vacuum manifold, and resuspension in 500 µL selection buffer. This procedure was repeated twice. Yeast were then resuspended in 250 µL selection buffer containing 2 µM BG-647 or BG-546 and incubated at room temperature for 3 hours on a rotating platform. Cells were then washed twice following the above washing procedure, ending in a final resuspension volume of 250 µL selection buffer.

For HEPN β-AR ICL3 staining (Figure 3b, Supporting Figure 3a-f), 1*10^6^ fluorophore conjugated yeast were stained with fluorescently labeled HEPN ICL3 for 1 hour at 4°C on rotating platform, washed once in 500 µL selection buffer. Samples were then flown through a flow cytometer (BD FACSymphony A3, low flow rate).

For DR HEPN ICL3 staining (Figure 6i), 5*10^5^ fluorophore conjugated yeast were stained with fluorescently labeled HEPN ICL3 for 1 hour at 4°C on rotating platform, washed twice with 150 µL selection buffer. Samples were then flown through a flow cytometer (Thermofisher Attune NxT, 25 µL/min flow rate).

For HEPN β-AR ICL3 staining of Nblib (Supporting Figure 4a-d), 1*10^6^ induced yeast were stained with 0.3 µM fluorescently labeled HEPN ICL3 and 10 µg/mL Anti-HA 647 antibody for 1 hour at 4°C on rotating platform, washed once in 500 µL selection buffer. Samples were then flown through a flow cytometer (BD FACSymphony A3, low flow rate).

Flow cytometry analysis was performed using the R Bioconductor suite (flowCore, flowWorkspace, openCyto, ggCyto packages) (Supplementary Figure 2). Non debris was gated on FSC.A and SSC.A parameters using the flowClust2d function (K=1, otherwise default parameters). Single cells were gated on the FSC.A and FSC.H parameters using the singletGate function (default parameters). Cells expressing Vhh (BG-488/BG-647 conjugated to yeast, or yeast stained with Anti-HA 647) were gated from non-expressing cells using the quantileGate function (top 5% of cells for Supplementary Figure 4a-d, top 10% of cells for all other figures). Median fluorescence intensity values of HEPN-ICL3 channels were calculated from this population.

Concentration response values (Expression positive – Expression negative population) were fit to a saturation binding equation:

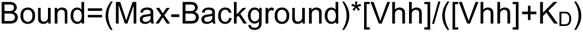

Values are plotted relative to the fit (Max) value of each biological replicate of each condition.

### Adherent HEK 293 cell culture

HEK293 cell lines were cultured in Dulbecco’s modified eagle medium supplemented with 10% (v/v) fetal bovine serum (FBS, Life Technologies, cat#26140079), 20 mM HEPES pH 7.4, and 1x GlutaMAX (Thermofisher cat#35050061) at 37°C with 5% CO_2_.

Cells were seeded the day prior to transfection at 2.5*10^4^ cells/cm^2^ (0.7 mL well volume for 12-well, 2 mL well volume for 6-well), with cell density determined using a Countess II automated cell counter (Thermofisher). For each well of a 12-well plate, 0.5 µg plasmid DNA, 1.5 µL XtremeGENE HP (Sigma-Aldrich cat#6366244001), and 100 µL Opti-MEM were combined, incubated for 15-30 min, and added to seeded wells. For 6-well plates, 1 µg plasmid DNA, 3 µL XtremeGENE HP, and 100 µL Opti-MEM were used to transfect cells following the above procedure.

### cAMP accumulation assay

Human GPCR genes (ADRB1-3) and Vhh genes (VhhL5v4A, VhhH7, Nb0.1-0.6) were cloned into the pcDNA5/FRT vector. Receptor-Vhh fusion constructs were assembled as SPASM sensors, with Gly-Ser-Gly repeats between domains (Receptor-4xGSG-mCitrine-4xGSG-10 nm ER/K linker-4xGSG-mCerulean-4xGSG-Vhh)^28^. Control constructs lacked Vhh fusion at the C-terminus. HEK293T Flp-In T-Rex cells (Thermofisher, cat#R78007) were transfected as indicated in the *Adherent cell culture* section. Optimal transfection times, such that mCerulean fluorescence intensity was roughly matched between compared constructs, varied (Methods Table 3).

**Methods Table 3.** Transfection times for second messenger assays. Time (hrs.) refers to the incubation time between adding transfection reagent to wells and cell harvesting.

| **Construct** | **Figure** | **Time (hrs.)** |
|---|---|---|
| β2AR control (-) | Supporting Figure 1g, Figure 3d-e, Figure 4c,d,i, Supporting Figure 4j | 17 |
| β2AR Vhh fusion |  | 19 |
| β3AR control (-) | Figure 4b,d,f,h,j, Supporting Figure 4i,j,l,m | 18 |
| β3AR Vhh fusion |  | 20 |
| β1AR control (-) | Figure 4c-d | 24 |
| β1AR Vhh fusion |  | 26 |
| β-AR only controls | Figure 5e-f, Supporting Figure 5c-h | 20 |
| β-AR, Vhh-CAAX co-transfection |  | 23 |
| CCK1R control (-) | Figure 6e-f, Supporting Figure 6c-g | 23 |
| CCK1R Vhh Fusion |  | 26 |
| CCK2R control (-) | Figure 6g-h, Supporting Figure 6h | 21 |
| CCK2R Vhh Fusion |  | 21 |
| DR, Vhh-CAAX co-transfection | Figure 6j-k, Supporting Figure 6i-j | 28 |

Cells were harvested by using ∼0.7 mL of media from each well to gently shear and resuspend the cells by pipetting. The cell mixture was centrifuged (3 min, 350x g) and media was removed using a vacuum manifold. The cell pellet was resuspended in 0.5 mL of cAMP assay buffer (PBS with 0.1% (w/v) glucose). The cells were washed once by repeating this procedure. Cell suspensions were then counted the cells a Countess II hemocytometer and diluted to 1.5*10^6^ cells/mL.

Expression level and basal FRET ratios of the GPCR constructs in were estimated through fluorescence. 100 µL of cell suspension was loaded into an optical quartz cuvette. Fluorescence spectra for mCerulean (Horiba Fluoromax 4, excitation 430 nm, emission scan 450-600 nm, bandpass 4 nm) and mCitrine (Horiba Fluoromax 4, excitation 490 nm, emission scan 500-600 nm, bandpass 4 nm) were acquired for each condition. The following metrics were assessed for optimal expression: mCerulean peak emission (excitation 430 nm/475 nm) of ∼1.0±0.3 (*10^6^) counts and mCitrine peak emission (excitation 490 nm/emission 525 nm) of 2.0 ± 0.6 (*10^6^) counts.

Resuspended cells were added 1:1 with a 2x concentration of isoproterenol (10 µL final) or buffer into an opaque 384-well flat-bottom plate (Greiner Bio-One) in quadruplicate and incubated at room temperature for 10 minutes. Reactions were quenched and processed for the cAMP-Glo Assay (Promega cat#V1501) following the manufacturer’s instructions. Luminescence was measured on a Tecan infinite 200 pro plate reader (500 ms integration, one measurement per well).

Samples with final cell density or receptor expression levels outside of the bounds for desired sample collection were flagged as potential failed sample replicates. Flagged wells that were outliers (absolute Z score greater than 3) in comparison to other sample replicates were omitted.

Dose response curves were fit following the procedure described in the *GPCR ΔFRET Assays* section. Curve fitting was performed for each independent experiment, and fit parameters (E_max_, EC_50_) were compared statistically across independent experiments.

### cAMP inhibition assays

Human ADRB2-3 were cloned into the pcDNA5/FRT vector with a C-terminal mCitrine tag separated from the receptor by a 2xGSG linker. Human DRD2-3 were cloned into the pcDNA5/FRT vector with an N-terminal lucy-rho tag for enhanced cell surface expression^64^. Vhh constructs were fused to either a C-terminal mCerulean (VhhH7, Nb0.2) or a C-terminal TagRFP (Nb2.1, D3R control Vhh) and CAAX motif for plasma membrane anchoring^65^.

For dopamine receptor experiments (Figure 6, Supporting Figure 6), HEK293T Flp-In T-Rex cells were co-transfected with DRD and Vhh constructs at a 2:1 Vhh:Receptor plasmid ratio as indicated in the *Adherent cell culture* section. For β-adrenergic receptor experiments (Figure 5, Supporting Figure 5), HEK293T ΔGsix cells^34^ were co-transfected with ADRB and Vhh constructs at a 3:1 Vhh:Receptor plasmid ratio as indicated in the *Adherent cell culture* section. Optimal transfection times, such that mCitrine/mCerulean/TagRFP fluorescence intensity was roughly matched between compared constructs, varied (Methods Table 3). For pertussis toxin treated controls (Supporting Figure 5g), media was aspirated 4-6 hours after transfection and replaced with fresh media containing 1 µg/mL pertussis toxin (Fisher Scientific cat#3079).

Cells were harvested after transfection following the procedure outlined in the *cAMP accumulation assay* section. cAMP assay buffer was supplemented with 0.25 mM isobutyl-1-methylxanthine (IBMX, Sigma-Aldrich cat#I5879). cAMP was measured using the procedure described in the *cAMP accumulation assay* section. For dopamine receptor experiments, cells were stimulated with 3 µM forskolin (Sigma-Aldrich cat#F6886), or 3 µM forskolin with quinpirole hydrochloride (Sigma-Aldrich cat#Q102). For β-adrenergic receptor experiments, cells were stimulated with 10 µM forskolin, 10 µM forskolin with terbutaline hemisulfate (Sigma-Aldrich cat#T2528), or 10 µM forskolin with mirabegron (MedChemExpress cat#HY-14773).

Dopamine receptor experiments are plotted as the ratio of forskolin and quinpirole treatment to forskolin only.

Dose response curves were fit following the procedure described in the *GPCR ΔFRET Assays* section. Curve fitting was performed for each independent experiment, and fit parameters (E_max_, EC_50_) were compared statistically across independent experiments.

### IP1 accumulation assay

Human GPCR genes (CCK1R, GASR) and Vhh genes (Nb1.4, CCK1 control Vhh) were cloned into the pcDNA5/FRT vector. Receptor-Vhh fusion constructs were assembled as SPASM sensors, with Gly-Ser-Gly repeats between domains (Receptor-4xGSG-mCitrine-4xGSG-10 nm ER/K linker-4xGSG-mCerulean-4xGSG-Vhh)^28^.

Transfection and cell harvesting followed the procedure outlined in the *cAMP accumulation assay* section (Methods Table 2). Cells were resuspended in IP1 stimulation buffer (10 mM HEPES pH 7.4, 1 mM CaCl_2_, 4.2 mM KCl, 145 mM NaCl, 5.5 mM glucose, 50 mM LiCl).

Resuspended cells were added 1:1 with a 2x concentration of CCK-8 (Cayman Chemical cat#23371) (70 µL final) into an opaque 96-well U-bottom plate (Greiner Bio-One). Plates were incubated at 37°C for 2 hours to stimulate IP1 production. Reactions were quenched and processed for the IP1 HTRF Assay (CisBio cat#62IPAPEC), following a protocol modified to achieve a higher signal to noise ratio. 15 µL of D2-conjugated IP1 resuspended in lysis buffer (CisBio) and 15 µL of terbium cryptate conjugated anti-IP1 antibody resuspended in lysis buffer (CisBio) were added to the stimulated cell mixture. Cell lysate was equilibrated for 1 hour at ambient temperature with shaking (500 rpm). Reactions were transferred in quadruplicate (4 x 20 µl) to a 384-well plate for technical replicates. Fluorescence readings (Flexstation3, Molecular Devices) of acceptor D2 (excitation 340 nm, emission 665 nm, cutoff 630 nm) and donor terbium cryptate (excitation 343 nm, emission 620 nm, cutoff 570 nm) were acquired with a delay of 50 µs and an integration time of 300 µs. FRET ratio for each reading was calculated as the ratio of acceptor emission to donor emission. IP1 signal for a drug and transfection combination was calculated as the average FRET ratio of a given transfection condition without drug treatment subtracted from the average FRET ratio of a of a given transfection condition with drug treatment.

Dose response curves were fit following the procedure described in the *GPCR ΔFRET Assays* section. Curve fitting was performed for each independent experiment, and fit parameters (E_max_, EC_50_) were compared statistically across independent experiments.

### Brown adipocyte cell culture

hTERT-hBA cells (ATCC cat#CRL-4062) were grown in advanced DMEM/F12 media (Gibco cat#12634010) supplemented with 10% w/v FBS, 1% w/v penicillin/streptomycin, and 4 ng/mL basic fibroblast growth factor (Gibco cat#100-18B-10UG) in 6-well (Red Oil O staining) or 96-well tissue culture treated plates (Brown Adipocyte cAMP, Lipolysis assays) (37°C, 5% CO_2_ for all human cell assays). At 80% confluency, the advanced DMEM/F12 was exchanged for the same composition without basic fibroblast growth factor. At 100% confluency plus an additional 2 days, the media was exchanged for advanced DMEM/F12 supplemented with 2% FBS, 1% penicillin/streptomycin, 0.5 µM human insulin (Tocris cat#3435), 2 nM triiodothyronine (T3) (Tocris cat#6666), and 3.3 nM bone morphogenic protein 7 (Gibco catv#120-03P-10UG). 6 days later, the media was exchanged for advanced DMEM/F12 supplemented with 2% FBS, 1% penicillin/streptomycin, 0.5 µM human insulin, 2 nM T3, 33 µM Biotin, 0.5 mM IBMX, 0.1 µM dexamethasone (Life Technologies cat#A13449), 30 µM indomethacin (Thermofisher cat#J63255.03), 17 µM pantothenic acid (Thermofisher cat#A16609.22), and 2 µM rosiglitazone (Cayman Chemical cat#71740). 7 days later, the media was exchanged for the same composition of media without rosiglitazone.

14 days later, with the media exchanged for fresh media once after 7 days, wells were transfected with 100 ng/well pcDNA-Vhh constructs using Lipofectamine 3000 (Life Technologies cat#L30000015) following the manufacturers specifications. After 24 hours, the media was exchanged for advanced DMEM/F12 without FBS or antibiotic for serum starvation. For pertussis toxin treated cells, media was exchanged for advanced DMEM/F12 without FBS or antibiotic containing 1 µg/mL pertussis toxin. After an additional 24 hours, cells were treated with advanced DMEM/F12 supplemented with 0.25 mM IBMX for 1 hour.

Primary subcutaneous preadipocytes (Zen-Bio Inc., cat#SP-F-2, lot#LM030419A) were collected isolated adipose tissue of a healthy donor (non-diabetic subject, body mass index 25–29.9). Cells were differentiated into mature adipocytes following the manufacturers specifications. Cells were plated on black 96-well plates (p/n) at 40,625 cells/cm^2^ (150 µL well volume) in preadipocyte medium (Zen-Bio Inc., cat#PM-1). 48 hours later, media was exchanged completely for adipocyte differentiation media (Zen-Bio Inc., cat#DM-2). 7 days later, 90 µL/well of the adipocyte differentiation media was exchanged for 120 µL/well adipocyte maintenance media (Zen-Bio Inc., cat#AM-1). 90 µL/well adipocyte maintenance media was exchanged for fresh adipocyte maintenance media every 48 hours for three times for 6 days total. On the next day, cells were transfected with 100 ng/well pcDNA-Vhh constructs using Lipofectamine 3000 following the manufacturers specifications. After 24 hours, 90 µL/well adipocyte maintenance media was exchanged for fresh adipocyte maintenance media.

### Red oil O staining

Plated cells were washed twice in 1 mL PBS. Cells were fixed in 1 % paraformaldehyde (Life Technologies cat#PI28908) for 1 hour at room temperature and washed in 1 mL PBS. 1 mL 0.5% red oil O (Thermofisher cat#A12989.14) was added to each well. Wells were stained for 4 hours at room temperature on an orbital shaker (50 rpm). Red oil O was removed by pipetting, and wells were washed 5 times in PBS. Wells were observed on a tissue culture microscope with a 40x objective.

Representative images were taken through the eyepiece with an iPhone 16e camera.

### Brown adipocyte cAMP assay

Media was removed by vacuum manifold. Cells were stimulated with isoproterenol or forskolin in 100 µL Krebs Ringer bicarbonate buffer (20 mM HEPES pH 7.4, 5 mM KH₂PO₄, 1 mM MgSO₄, 1 mM CaCl₂, 136 mM NaCl, 4.7 mM KCl, 4% w/v fatty acid free BSA (Sigma-Aldrich cat#126609), 1 unit/mL adenosine deaminase (Roche cat#10102105001), 20 nM phenyl isopropyl adenosine (Sigma-Aldrich cat#P4532) for 10 minutes. Cells were washed twice in ice-cold PBS, and cAMP was detected using the cAMP-Glo assay following the manufacturer’s specifications.

### Lipolysis assay

48 hours after transfection, media was removed by vacuum manifold. Cells were stimulated with isoproterenol or forskolin in 100 µL Krebs Ringer bicarbonate buffer with 5 mM glucose for 45 minutes. 50 µL was removed from wells, incubated for 10 min at 4°C, 20 min at 60°C, and frozen at -4°C. Each sample was then processed in duplicate using a free glycerol determination kit (Cayman Chemical cat#10011725). 10 µL of sample was combined with 40 µL free glycerol reagent and incubated for 15 minutes at room temperature with shaking (500 rpm). Absorbance at 540nm was measured on a Tecan infinite 200 pro plate reader (9 nm bandwidth, 25 flashes per well). Absorbance signal from drug conditions was subtracted from their corresponding buffer only condition and converted into nmol free glycerol from a free glycerol standard.

### Respiration assay

48 hours after transfection, media was removed from each well by vacuum manifold and replaced with 90 µL basal medium (Zen-Bio Inc., cat#BM-1) with 2% (w/v) BSA. Cells were equilibrated in this media at 37°C for 1 hour in an incubator without CO_2_ injection. 5 µL of drug stock (iso (10 µM final), Oligomycin (2 µM final, Cayman Chemical, cat#11341), Antimycin A complex (2.2 µM final, Cayman Chemical, cat#34799), Rotenone (0.11 µM µM final, Cayman Chemical, cat#13995) was added to each well, as well as 5 µL of oxygen consumption rate probe (Cayman Chemical, cat#502880) were added to each well. Wells were then overlayed with 100 µL mineral oil pre-warmed to 37°C (Cayman Chemical, cat#502880). Fluorescence was measured on a Tecan infinite 200 pro plate reader (top read, excitation 380nm, emission 650nm, gain 85, lag time 30 µs, integration time 100 µs, 50 reads per well) over a two hour time course with the plate reader warmed to 37°C.

Oxygen consumption rate of each condition was measured as the slope of the initial increase in fluorescence intensity (fluorescence/time (s)). Each condition was measured in technical duplicate.

### ICL3 sequence analysis

Human GPCR sequences were obtained through GPCRdb^66^. Residues were compared for sequence variability based on GPCRdb sequence numbering^44^. ICL3 residues included bordering transmembrane helical sections (TM5.60-TM6.37). N-terminal and C-terminal segments were determined based on relative location to the respective N- and C-termini of the ICL3 sequence (residues 8-20 from the TM5.60 for N-terminal, residues 30-18 from TM6.37 for C-terminal). Residues composing the Class A or Class B2 ligand binding pocket were taken from GPCRdb. Residues composing allosteric sites were designated as 6 Å from the allosteric ligand in corresponding structures.

Shannon entropy (-∑p(x)*log(p(x))) was computed within receptor sub-family for each position based on amino acid chemical properties (nonpolar: G, A, V, L, I; aromatic: F, Y, W; sulfonated: C, M; small polar: S, T; positive: K, R, H, negative: D, E; large polar: N, Q; proline: P). Sequence variability for each residue was calculated as the Shannon entropy of a given position relative to the maximum potential Shannon entropy, based on the number of sequences in each set. Sequence variability was averaged across all residues in each set.

### Molecular dynamics simulations and conformational analysis of β2AR containing the full ICL3

In our previous study^4^, we performed extensive multi-scale MD simulations to sample the conformational heterogeneity of the full length ICL3 in β2AR. These all-atom MD simulations of β2AR with full-length ICL3 were experimentally validated using FRET conformational ensemble sensors. The absence of ICL3 in any resolved crystal or cryo-EM structures necessitated the use of computational modeling to construct the ICL3 loop. To study the effect of multiple lipids on the GPCR conformation ensemble, each starting structure was embedded in an equilibrated multi-component lipid bilayer designed to mimic the native plasma membrane composition. The extracellular leaflet consisted of POPC, DOPC, POPE, DOPE, sphingomyelin (POSM), GM3 (PNG3), and cholesterol at a molar ratio of 20:20:5:5:15:10:25, whereas the intracellular leaflet contained POPC, DOPC, POPE, DOPE, POPS, DOPS, PIP2, and cholesterol at a ratio of 5:5:20:20:8:7:10:25. Five independent lipid bilayer conformations with distinct lipid distributions were generated for each receptor conformation to account for stochastic lipid organization around the receptor. After equilibration we performed 10 µs of coarse grain MD (CGMD) simulations with Martini2.2 forcefield^67^. The coarse grain lipid bilayer models were converted to all-atom models using the script “backward.py” from the Martini website^68^. We extracted 5 different cell membrane lipid configurations for all-atom MD simulations as described in detail in our previous work^69^. We then inserted our initial state models of β2AR into these lipid configurations. After elimination of steric clash between the receptor and lipids, we ended up with five GPCR-lipid bilayer complexes.

### All-atom MD simulation protocol

Each GPCR-lipid bilayer complex was solvated with water and neutralized with 150 mM of KCl. The disulfide bonds were built according to the disulfide bonds listed in the 6E67 structure’s template PDB file. The minimization-heating-equilibration-production was carried out as previously described^70–73^. Each GPCR-lipid bilayer complex was minimized and equilibrated using a 50 ns NPT equilibration simulation protocol (constant Number of particles, Pressure and Temperature). Equilibration was performed starting with position restraints placed on the receptor, heavy atoms of the ligand, and heavy atoms in the head group of the lipid. The force constant on the position restraints was reduced from 5 to 0 kcal/mol-Å by a 1 kcal/mol-Å interval per 10 ns simulation window. The last 10 ns of equilibration simulations were performed with no constraints. Starting from the last frame of the equilibration protocol, we performed 500 ns all-atom MD simulation runs with NPT ensemble at 310 K with 2 fs time step using GROMACS with CHARMM36mFF^74^. We stored MD snapshots every 20 ps. The non-bond interactions in each simulation were calculated with a cutoff of 12 Å. The particle mesh Ewald method was applied to calculate van der Waals interactions^75^. The temperature was maintained at 310K using Nose-Hoover thermostat^76^ and pressure at 1 atmosphere using Parrinello-Rahman method^77^.

### Conformational clustering of the ensemble of full β2AR conformations from MD simulations

To streamline the trajectory data for subsequent analysis, our strategy is two-fold. We clustered the 16.5 μs trajectories ensemble and extracted the representative starting conformations of β2AR containing the full intracellular loop 3 (ICL3). These representative conformations from clustering were used for analysis as well as starting conformations for simulating the QDG-AAA and GRF-AAA mutant β2AR systems as described below.

Briefly, the covariance matrix of Cα atomic fluctuations was first calculated from the aggregated trajectories. Principal component analysis (PCA) was then performed using the Cα coordinates of the receptor to capture the dominant collective motions.

The resulting principal components were subjected to K-means clustering to partition the conformational ensemble into 12 distinct conformational clusters spanning inactive-, intermediate-, and active-like transmembrane (TM) conformations together with diverse open and closed ICL3 conformations. The centroid structure from each cluster was selected as the representative starting structure for subsequent mutant simulations.

System preparation and all-atom molecular dynamics simulations for the mutants To investigate the functional roles of the GRF and QDG motifs within ICL3, alanine-substitution mutants (GRF-AAA and QDG-AAA) were generated for each of the 12 representative β2AR conformations using Maestro (Schrödinger, LLC). The corresponding wild-type structures were processed identically, resulting in three simulation systems: wild type, GRF-AAA, and QDG-AAA. Each receptor was embedded in an equilibrated multi-component lipid bilayer as described above.

All systems were solvated with explicit water and neutralized with 0.15 M KCl.

Following energy minimization and equilibration, production simulations were performed using the CHARMM36m force field in the NPT ensemble at 310 K and 1 bar.

Temperature was maintained using a thermostat, and pressure was controlled using the Parrinello-Rahman barostat. Electrostatic interactions were calculated using the particle mesh Ewald (PME) method with a real-space cutoff of 1.1 nm. The simulation box dimensions were approximately 9 × 9 × 12 nm³, with minor variations arising from differences in lipid packing among the five independently generated membrane systems.

For each of the 12 starting conformations, five independent production simulations of 0.5 μs were performed, yielding an aggregate sampling of 2.5 μs per starting conformation and 30 μs for each receptor mutant system. Unless otherwise stated, analyses were performed using the combined trajectories from the five replicate simulations corresponding to each starting conformation.

To test for convergence of the MD simulations, we calculated the RMSD of the TM region over the entire simulation ensemble. The resulting RMSD distribution indicates that the TM region fluctuates by approximately ±1 Å relative to the initial production structure, demonstrating that the transmembrane domain remains structurally stable throughout the simulations.

### Principal Component Analysis of ICL3 conformational ensembles

To characterize the conformational dynamics of ICL3, the loop was partitioned into eight sequential groups of three residues (GRF, HVQ, NLS, QVE, QDG, RTG, HGL, and RRS). For each trajectory frame, the center of mass (COM) of the Cα atoms within each segment was calculated and its distance to the COM of the Cα atoms comprising ICL1 (residues 55-65) and ICL2 (residues 134-146) was determined. Because alanine substitutions preserve the Cα backbone, identical structural descriptors could be calculated consistently for the wild-type and mutant receptors.

This procedure generated a 16-dimensional feature vector for every trajectory frame, consisting of the distances between each of the eight ICL3 segments and the two intracellular reference loops (8 × 2 distances). These descriptors provide a compact representation of the global ICL3 conformation while preserving its relative positioning with respect to the intracellular surface of the receptor.

Principal component analysis was performed on the resulting distance matrix. The first two principal components explained more than 80% of the total variance and were therefore retained for subsequent analyses (Supporting Figure 2a).

Conformational landscapes were visualized by projecting the trajectories onto the PC1-PC2 space and estimating the probability density using kernel density estimation. We also performed a bootstrap analysis by randomly resampling 10% of the data. The resulting free-energy landscape was highly consistent with that obtained from the full dataset, demonstrating that our analysis is robust and not sensitive to the specific subset of conformations used.

### Bayesian network model for computational validation of the HEPN system as an effective approximation of full β2AR for characterizing ICL3 conformational ensemble

Our previous study combining extensive all-atom MD simulations (22 μs total sampling) with FRET sensor measurements of β2AR containing the full ICL3 demonstrated that ICL3 adopts multiple “open” and “closed” conformations, thereby acting as a secondary autoregulatory determinant of β2AR activity^4,20^. We constructed a Bayesian network (an interpretable machine learning model) from the full MD trajectory dataset, using the software BaNDyT previously developed in our group^18,78^, to quantify conditional independence between different regions of the receptor. Bayesian network is a graphical representation of the joint probability distribution of a set of random variables (nodes in the network), where the network topology (directed acyclic graph) reflects relationships among the nodes (i.e., which nodes are directly dependent on, or conditionally independent of, other nodes). In our network model, learned from the MD data, the nodes are the residues of β2AR, and the edges reflect the co-dependency in the dynamic movement between the residues with the edge weights quantifying the co-dependency strength. The weighted degree of a given residue is defined as the sum of the weights of all edges connected to that residue^18,19^ and corresponds to an aggregated dependency strength of the given residue. We used the interaction energies of each residue with other residues within a 12 Å radius, calculated in every MD simulation snapshot, as input variables, and generated 100 Bayesian network bootstrap-with-replacement replicates, to assess the robustness and statistical variability of the inferred network properties. We report the mean and standard deviation, demonstrating that the observed dependencies are highly reproducible across independent network reconstructions.

We split the β2AR receptor into three disjoint sets of residues which correspond to the ICL3 structure (ICL3), intracellular sections of the TM5 and TM6 structure incorporated into HEPN ICL3 (TM5/6), and the remaining β2AR structure (rβ2AR). The first and second sets together compose the entire HEPN sub-system, and the combination of all three sets yields the entire β2AR receptor. One key benefit of Bayesian networks is the well-defined framework to define probabilistic dependence and independence between sets of the network nodes. For a given set of residues, ICL3, we compute the union of the immediate informational neighborhood (IN) of every residue, yielding the entire IN of ICL3, denoted by IN(ICL3). By construction, IN(ICL3) defines the set of nodes in TM5/6 and rβ2AR that make ICL3 conditionally independent of all other residues in the receptor. Therefore, we measure the quantity of TM5/6 residues that are elements of IN(ICL3) for inclusion of different TM5 and TM6 residues. Starting at the intracellular end of TM5, residues were added incrementally toward the extracellular end, creating a sequence of unique sets of TM5/6 residues. For each set of TM residues, we count the number of nodes as well as the number of edges and the total edge weight that are elements of IN(ICL3) (Supporting Figure 1 d-e). Under perfect conditions, the number of TM5/6 nodes in IN(ICL3), together with the number of edges and the total edge weight, would plateau, and any residues included above the elbow point would result in a valid approximation to characterizing the ICL3 region in the context of the full β2AR. Alternatively, for an ill-conditioned situation, this quantity would continue increasing from the intracellular end to the extracellular end of TM5, in which case there would be no optimal number of residues to include. The HEPN ICL3 sub-system exhibits convergence towards a single value; therefore, the *in silico* analysis supports β2AR HEPN ICL3 as a valid approximation for characterizing ICL3 conformational ensembles.

### Software

Fluorescence lifetime data were fit in DAS6 (Horiba). Curve fits were performed in Excel using the Solver add-in; figures of fitted data were generated in Excel. Statistical analyses were performed and figures were generated in RStudio (2026.07.1+147) using the ggplot2 package. Image processing was performed in Fiji^79,80^. Molecular structure representations were created using PyMol (version 3.1.8).

## Data Availability Statement

Molecular dynamics simulation data and analysis is available at https://doi.org/10.5281/zenodo.21631053.

## Contributions

F.S., and S.S. conceptualized the study. M.B. performed experiments and conducted data analysis for the β2AR ICL3 conformational sensor and CCKR signaling assays. F.S. conducted all other experiments and corresponding data analyses. M.S. performed the MD simulations; G.K. and M.S. generated the Bayesian Network Models from MD simulation trajectories. G.K., S.B., A.S.R. and M.S., developed the computational protocol for calculating dependencies between structural regions in proteins used for rationalizing HEPN in this manuscript; M.S., N.M., and N.V., discussed and performed the MD simulation-based analyses. F.S. prepared the figures. F.S. and S.S wrote the manuscript. M.S., G.K., A.S.R., S.B., N.M., and N.V., wrote the computational parts of the manuscript and contributed to editing the rest of the manuscript.

## Acknowledgements

Supported by the NIH (R35-GM126940 (S.S.), R01-LM013876 (N.V., A.S.R. and S.B.), and R35-GM156498 (N.V.)), the University of Minnesota (CBS Innovation, Collaboration and Entrepreneurship Initiative to F.S.), and the City of Hope (Dr. Susumu Ohno Chair in Theoretical Biology and Susumu Ohno Distinguished Investigator Fellowship to A.S.R. and G.K.).

