## Supplementary Figures for "Selective modulation of G protein coupled receptor signaling through the third intracellular loop"

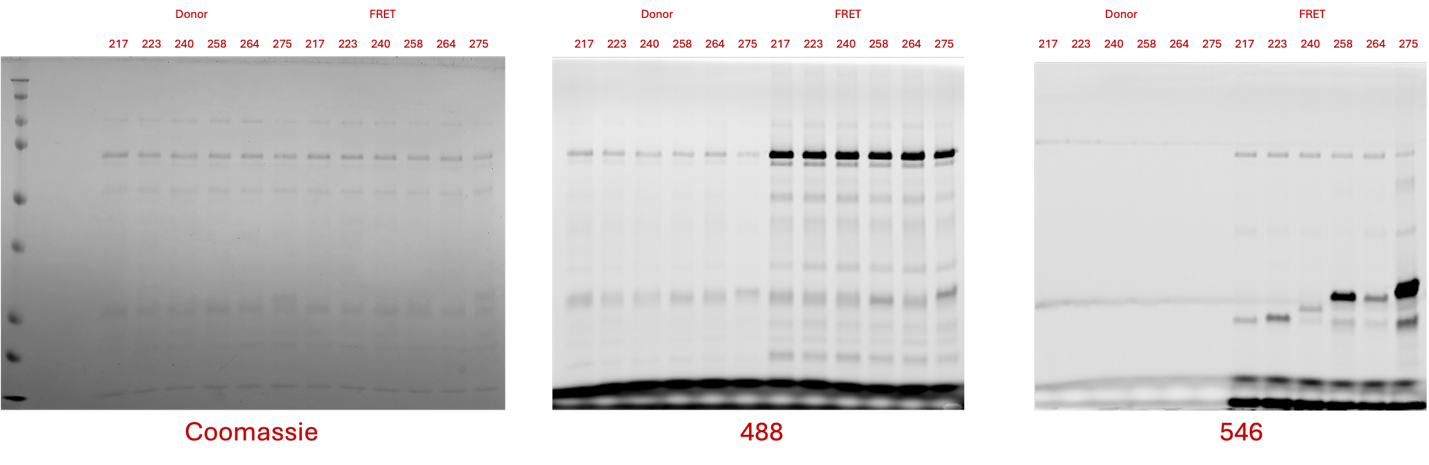

**Supplementary Figure 1.** Uncropped gel image from Supporting Figure 1h.

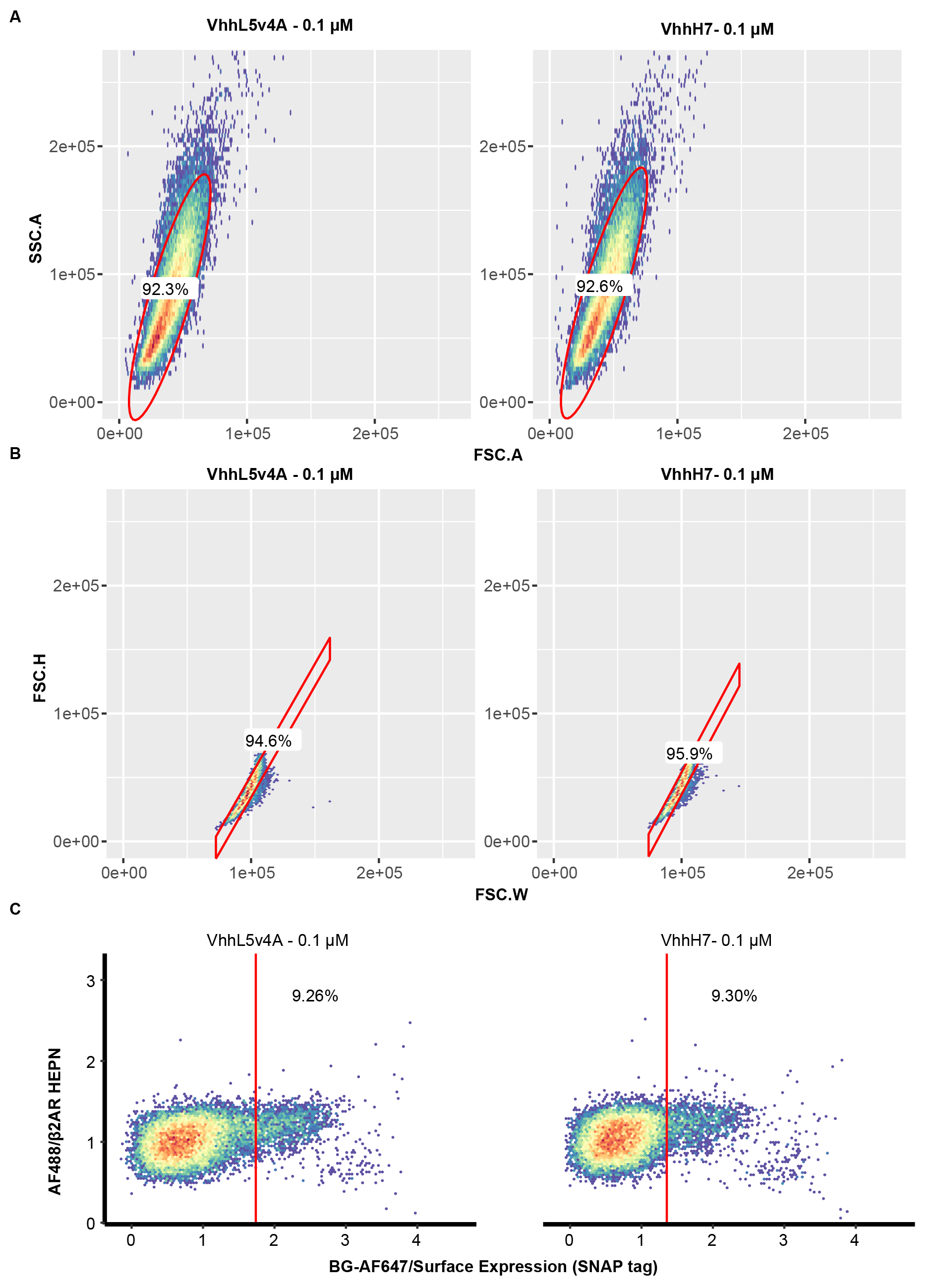

**Supplementary Figure 2.** Gating strategy for flow cytometry analysis. A- gating non debris from yeast cells, B- gating single yeast cells, and C- gating surface expression positive cells. Representative samples are from Supporting Figures 3c-d.
